# Proliferative Strategies of Hematopoietic Stem Cells: A Theoretical and Numerical Exploration

**DOI:** 10.64898/2026.12.07.771829

**Authors:** Yuri G. Vilela, Artur C. Fassoni

**Affiliations:** Institute of Mathematics and Computing, Universidade Federal de Itajubá, Av. B P S, 1303, Itajubá, 37500-185, Minas Gerais, Brasil; Institut für Medizinische Informatik und Biometrie, Technische Universität Dresden, Fetscherstraße, 74, Dresden, 01307, Sachsen, Deutschland

**Keywords:** hematopoietic stem cells, stem cell niche, clonal competition, invasion analysis, quiescence, demographic stochasticity

## Abstract

Hematopoietic stem cells (HSCs) interact with bone marrow niches that regulate their quiescence and possibly their proliferation. We study a multiclonal version of a recently proposed unified model, in which HSCs divide either in the active state (quiescence-independent proliferation) or upon activation from the quiescent state (quiescence-dependent proliferation). Building on the single-clone analysis, we introduce an invasion fitness that determines whether a clone can establish itself in a hematopoietic system dominated by a resident clone. Invasion depends not only on clonal fitness but also on how the invader’s proliferative strategy complements the compartment occupancy left by the resident clone. Consequently, less fit clones may invade and coexistence or bistability may emerge. Under neutral niche affinity, competition reduces to fitness alone, and equally fit clones coexist along a line of equilibria. Numerical simulations show that population expansion favors clones relying on quiescence-independent proliferation, whereas population decline favors quiescence-dependent proliferation. Finally, in a stochastic version of the model, clones that rely on quiescence-dependent proliferation reach fixation more often, despite their slower expansion. These results suggest that quiescence-dependent proliferation may be a strategy for long-term clonal persistence.

## 1 Introduction

The hematopoietic system is the physiological system composed of tissues responsible for the production, maintenance, and regulation of blood cells. At the core of this system are the hematopoietic stem cells (HSCs), which sustain blood formation throughout life through their unique capacity for self-renewal and differentiation (Cullen et al. 2014; Ema et al. 2014).

A central aspect of the HSC’s biology is their interaction with specialized microenvironments in the bone marrow known as *niches*, which they transiently occupy throughout their life cycle (Pereira et al. 2024; Pinho and Frenette 2019). While these niches are traditionally viewed as environments that preserve cell stemness and protect them from external stress, one aspect of niche interactions that has begun to receive greater attention is their role in regulating cell proliferation. Recent modeling studies have shown that models in which stem cell division requires prior passage through a quiescent state (*quiescence-dependent* proliferation) describe complex cellular dynamics, including clinical remission data, as well as classical models in which division does not require such a quiescent intermediate (*quiescence-independent* proliferation) (Pedersen et al. 2023; Vilela et al. 2026; Harnisch et al. 2026).

Although these distinct proliferation mechanisms are each capable of reproducing similar population dynamics in homogeneous settings, their differences become particularly relevant as we consider the HSC population not as a uniform pool of identical cells but rather as a heterogeneous community of interacting cellular lineages, or *clones*. The emergence of HSC clones that differ in a variety of functional traits is a natural process in the hematopoietic system, with even small differences in these characteristics translating into competitive advantages that shape long-term clonal evolution (Roeder et al. 2008; Challen and Goodell 2020). As a result, some lineages progressively expand and dominate the hematopoietic system, whereas others are gradually outcompeted. A natural question, then, is how different clonal traits interact with the surrounding microenvironment and how these interactions shape the long-term composition of the hematopoietic system.

Addressing these questions experimentally can be rather challenging due to the difficulty of pinpointing the lineage-specific traits of different clones. In this scenario, mathematical models provide an interesting approach, allowing us to understand how different biological mechanisms would impact the cellular dynamics in a controlled setting (Pedersen et al. 2023; Pujo-Menjouet 2016). In the hematological context, these models have been widely used to investigate the mechanisms underlying a variety of observed phenomena, including label dilution dynamics (Roeder and Loeffler 2002; Glauche et al. 2009), clonal competition and progression to monoclonality (Radtke et al. 2023; Vilela et al. 2026), and the development, progression, and treatment response of hematological diseases (Jäkel et al. 2018; Froid et al. 2026; Afenya et al. 2016; Stiehl et al. 2018).

In this work, we build upon the *unified model for HSC dynamics* proposed by Harnisch et al. (2026). Conceptually, this model arises from a series of previous works that explicitly incorporate HSC-niche interactions within the bone marrow (Wilson et al. 2008; Essers et al. 2009; Hoffmann et al. 2020; Morcos et al. 2022; Roeder and Loeffler 2002). This biological idea translates into the representation of the HSC population in two functional states, between which cells continuously transition: a *quiescent* state (*Q*), associated with a more deeply niche-engaged, quiescence-supporting condition, and an *active* state (*A*), in which cells are still niche-supported but less strongly quiescence-promoting, and in which they can proliferate and differentiate. As in Harnisch et al. (2026), niche engagement is used here as a modeling abstraction for a cell being sufficiently engaged with a local, quiescence-supporting microenvironment, rather than attachment to a fixed anatomical structure.

Moreover, the unified model incorporates the perspective that niche-induced quiescence may regulate not only stem cell maintenance but also proliferation. Accordingly, cells may divide upon activation from the quiescent state. This results in a model with two distinct modes of proliferation: *quiescence-independent* (QI) proliferation, in which active cells divide without first passing through a quiescent state, and *quiescence-dependent* (QD) proliferation, in which division requires prior passage through the quiescent state and occurs upon activation.

Although the mathematical formulation in Harnisch et al. (2026) inherently allows for heterogeneous populations, the formal analysis for this model provided there was limited to the single-clone scenario. Consequently, the mathematical conditions governing clonal competition, dominance, and coexistence within this framework remain unexplored. We bridge this gap by extending the analysis to multiclonal dynamics. Precisely, we systematically investigate, combining analytical and numerical approaches, how variations in the balance between quiescence-dependent and quiescence-independent proliferation mechanisms as well as in the clones’ affinity for each compartment (i.e., their inclination to remain in one compartment or the other) influence competition between distinct clones. We derive explicit analytical conditions that dictate which strategies are able to establish themselves among their competitors.

This paper is organized as follows: first, we introduce the mathematical framework, discuss its main biological assumptions, and revisit the characterization of the dynamics of single-clone populations, with particular emphasis on the existence and properties of homeostatic equilibria. Then, building upon these results, we investigate the invasion dynamics of competing clones and derive conditions under which clones with different proliferative strategies can establish themselves, followed by an analysis of the particular case of neutral niche affinity, i.e., in the case where clones do not favor any compartment over the other. Finally, we present numerical investigations of two-clone systems under different environmental conditions, exploring how different combinations of compartment affinity and proliferative strategies lead to contextual advantages, and explore the influence of stochasticity on long-term clonal survival.

## 2 The Unified Model for HSCs Proliferation Dynamics

Throughout this paper, we investigate the dynamical properties of the multiclonal version of the *unified model* introduced in Harnisch et al. (2026). The core idea of this model is the distinction between two functional cellular states: an *active* state, in which cells can proliferate and differentiate, and a *quiescent* state, associated with a more deeply niche-engaged, quiescence-supporting condition. The HSCs are able to transition between these states, with the possibility of activation from the quiescent state being accompanied by a proliferative event. As a result, proliferation can occur through two distinct mechanisms: *quiescence-independent* proliferation, corresponding to the division of an active cell, and *quiescence-dependent* proliferation, in which cell division follows passage through the quiescent state and occurs upon activation. These mechanisms correspond to the proliferation hypotheses underlying the models of Hoffmann et al. (2020) and Pedersen et al. (2023), respectively, which were integrated into the unified model by Harnisch et al. (2026).

Mathematically, the multiclonal unified model describes the dynamics of *n* competing HSC clones through a system of 2*n* ordinary differential equations (ODEs), with two state variables for each clone, corresponding to the quiescent cells and active cells. Precisely, the dynamics of clone *i* is governed by

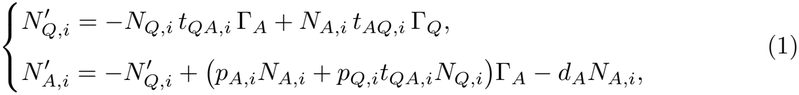

where *N*_*Q,i*_(*t*) represents the number of *quiescent cells* of clone *i*, and *N*_*A,i*_(*t*) represents the number of *active cells* of that clone at time *t*.

In this model, the number of quiescent cells changes exclusively through transitions between the two states. Precisely, cells leave the quiescent compartment through *activation*, occurring at rate *t*_*QA,i*_, and enter it through *deactivation*, occurring at rate *t*_*AQ,i*_, which correspond to the negative and positive terms of 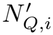, respectively. Moreover, since transitions depend on the occupancy of each compartment, these mechanisms are regulated in the model by the logistic-like factors

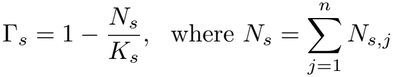

is the total population in compartment *s* ∈ {*A, Q*} considering all clones, and *K*_*s*_ denotes the compartment’s carrying capacity. Notice that these regulations incorporate site occupancy mechanisms operating at the compartment levels, so all clones are coupled through the shared dependence of Γ_*A*_ and Γ_*Q*_ on the total populations.

Importantly, whenever a cell activates, it leaves the quiescent compartment and enters the active compartment, and, conversely, whenever a cell deactivates, it leaves the active compartment and enters the quiescent one. This idea translates into the transition terms appearing with opposite signs in the equation for 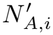, hence the term 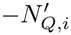 in that equation.

Besides the transition dynamics, the equation for the active compartment also accounts for both modes of proliferation. Precisely, active cells undergo quiescence-independent (QI) proliferation at rate *p*_*A,i*_, while a fraction of activation events is accompanied by cell division, leading to the quiescence-dependent (QD) proliferation term *p*_*Q,i*_*t*_*QA,i*_*N*_*Q,i*_. As with the transition rates, both proliferation mechanisms are regulated by the occupancy factor Γ_*A*_, reflecting the limited capacity of the active compartment.

Finally, active cells leave the system at rate *d*_*A*_, accounting for both stem cell differentiation and death. Unlike the other parameters, the removal rate *d*_*A*_ is assumed to be identical for all clones, meaning that clonal heterogeneity arises solely from different propensities for proliferation and state transitioning.

A schematic illustration of these dynamics is given in Figure 1.

**Fig. 1.**
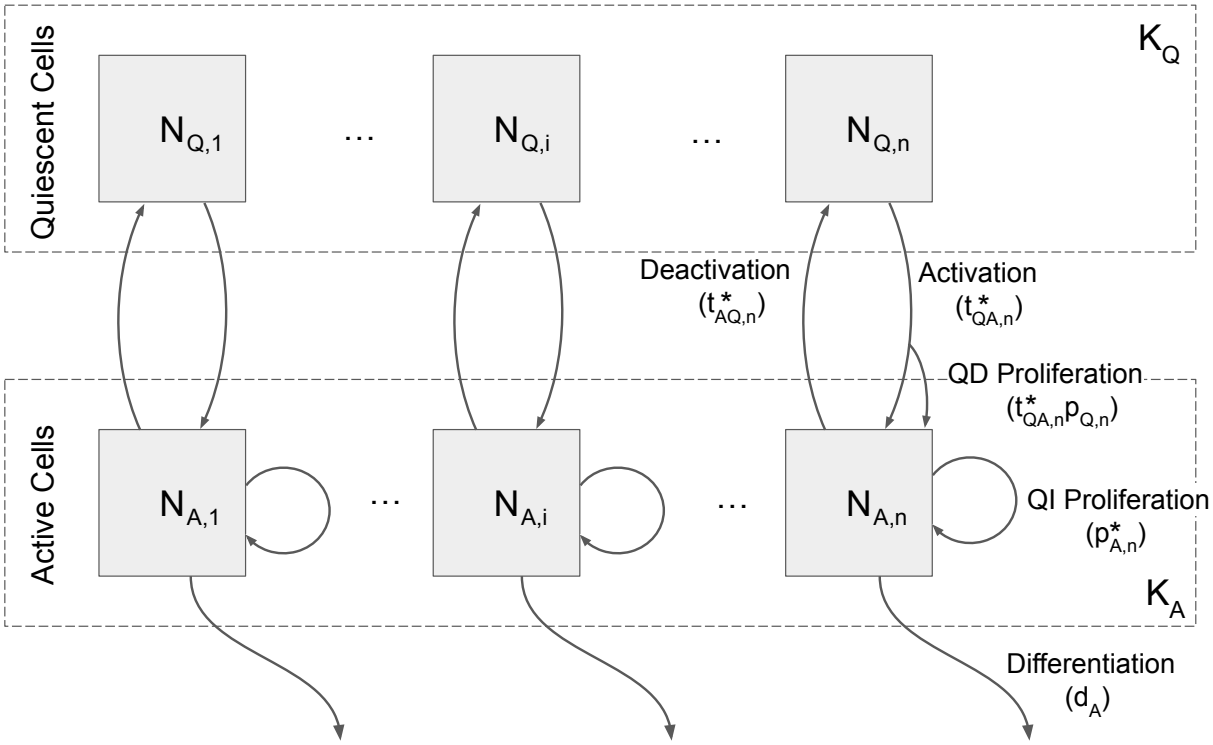
Schematic representation of the multiclonal unified model. Gray boxes indicate the *active* and *quiescent* compartments of each clone, with cell abundance *N*_*A,i*_ and *N*_*Q,i*_, respectively. Arrows indicate the flux of cells with rates given by (1). Transitions and proliferation are regulated by a logistic factor depending on the carrying capacities *K*_*A*_ and *K*_*Q*_ and the total population in each compartment, *N*_*A*_ and *N*_*Q*_.

### 2.1 Model Equilibria and Reduced Systems

It is immediate from (1) that the system always admits an extinction equilibrium *E*_0_ = **0**. However, the existence of additional equilibria is not trivial. We establish the following notation for the system equilibria:

- Extinction Equilibrium (*E*_0_): Refers to the equilibrium point with no cells of any clones, located at the origin of R^2*n*^.
- Partial Coexistence Equilibrium 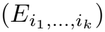: Refers to equilibrium points where only clones *i*_1_, …, *i*_*k*_ are present and all others are extinct. This class includes the single-clone equilibrium *E*_*i*_, where only clone *i* is present.
- Full Coexistence Equilibrium (*E*^*\**^): Refers to equilibrium points where *all* clones are present.

In what follows, we explore the dynamics of the model (1) with a special focus on single-clone equilibria. As we will shortly see, the dynamics around these points heavily influences the general dynamics of the model.

Although the existence and characterization of equilibria of (1) are generally nontrivial, several structural properties can be established directly from the model equations. An important observation that we can make is that new clones cannot arise spontaneously. Indeed, if

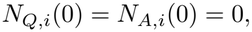

then the right-hand side of the corresponding equations in (1) vanishes identically and it follows that

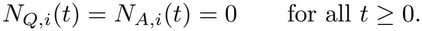

In particular, the extinction equilibrium *E*_0_ always exists, independently of the parameter values.

Furthermore, this invariance property implies a one-to-one correspondence between partial coexistence equilibria of the full multiclonal system and full coexistence equilibria of reduced systems obtained by restricting the dynamics to the surviving clones. Therefore, understanding the equilibrium structure of lower-dimensional systems provides direct information about the equilibria of the complete model.

### 2.2 The Monoclonal Model

We consider, as a first step, the monoclonal version of (1):

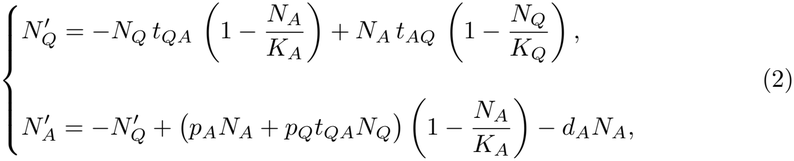

As shown in Harnisch et al. (2026), the system admits a positive homeostatic equilibrium 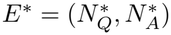 if and only if the HSCs *fitness*, defined as

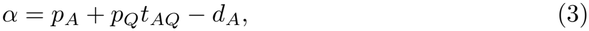

is positive. Notice that, in an empty environment (Γ_*A*_ = Γ_*Q*_ = 1), an active cell is removed at rate *d*_*A*_, so its expected total residence time in the active compartment, summed over all visits, is 1*/d*_*A*_. During this time it divides at rate *p*_*A*_ and enters the quiescent compartment at rate *t*_*AQ*_, each visit ending with an activation accompanied by a division with probability *p*_*Q*_. Hence the expected number of new HSCs generated by a single cell is

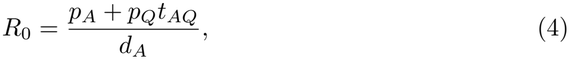

and *α* = *d*_*A*_(*R*_0_ −1), so that *α >* 0 if and only if *R*_0_ *>* 1. The condition *α >* 0 therefore has a natural biological interpretation: each HSC generates, on average, more than one new HSC before being lost, so that the population admits a positive homeostatic equilibrium.

At equilibrium, the quiescent population satisfies

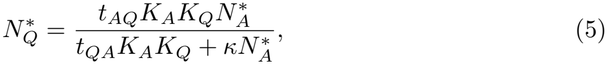

where

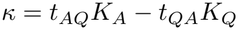

denotes the clone’s *niche affinity*, measuring its tendency to reside in the quiescent compartment. Biologically, a negative value of *κ* indicates that, relative to the compartment sizes, cells activate more rapidly than they deactivate, implying a tendency to remain in the active compartment. Conversely, a positive value of *κ* indicates that deactivation prevails over activation, leading cells to spend more time in the quiescent state.

The number of active cells in the equilibrium 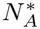 is the positive root of the quadratic polynomial

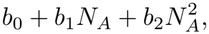

with coefficients

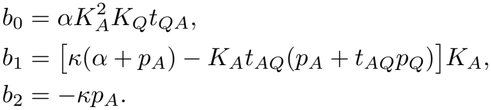

The analysis of this polynomial in Harnisch et al. (2026) shows that *α >* 0 is both sufficient and necessary for the existence of a positive root such that the denominator of (5) is also positive. Moreover, local stability analysis, combined with boundedness of solutions and the Bendixson–Dulac criterion, shows that whenever *α >* 0, the equilibrium *E*^*\**^ is globally asymptotically stable in 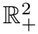, while the extinction equilibrium *E*_0_ is a saddle whose stable manifold lies outside the positive quadrant. Conversely, if *α <* 0, then *E*_0_ is the unique biologically relevant equilibrium and is globally asymptotically stable.

In the multiclonal model, these results immediately identify the monoclonal equilibria that may appear in the multiclonal system. Namely, for each clone *i*, we define its fitness as

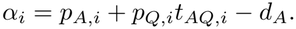

If *α*_*i*_ *>* 0, then the multiclonal model admits an equilibrium *E*_*i*_ in which clone *i* persists alone, while, if *α*_*i*_ *<* 0, clone *i* cannot sustain a positive monoclonal equilibrium and converges to extinction both in the complete and in the monoclonal subsystem.

Finally, we notice a property of this model, common in many systems with logistic regulation: in a positive homeostatic equilibrium, neither compartment reaches its carrying capacity. Indeed, if 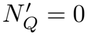 for 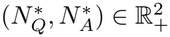 then 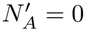 becomes

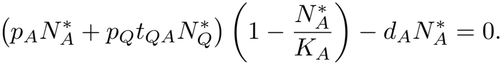

Since all parameters and populations are positive, the proliferation term must also be positive, implying

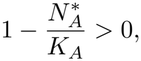

and therefore 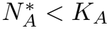.

Since the activation term in the equation for 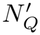 is multiplied by 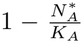, it is strictly negative at equilibrium so, to balance this loss, the deactivation term must be strictly positive, which also requires

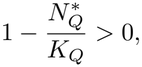

and hence 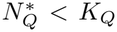. Therefore, every positive homeostatic equilibrium necessarily lies strictly below the carrying capacities of both compartments.

An analogous argument extends directly to the multiclonal system. Precisely, we have that at any non-negative equilibrium, the total population in each compartment is strictly below its carrying capacity, and we have

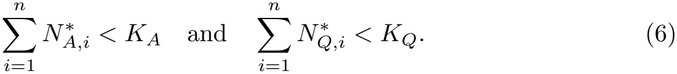

## 3 Theoretical Results

### 3.1 The Invasion Fitness

We proceed to investigate the invasion dynamics of the multiclonal system, that is, its response to small perturbations around a single-clone equilibrium. This analysis is particularly important for determining the conditions under which a mutant clone can successfully establish itself in an environment regulated by a native clone or, equivalently, when the resident clone is able to maintain its dominance of the hematopoietic system despite the introduction of new clones.

We assume here that all competing clones have positive fitness *α*_*i*_, since otherwise they would be extinct regardless of the competition. Therefore, without loss of generality, we analyze the stability of the single-clone equilibrium of clone 1, *E*_1_.

We recall from subsection 2.2 that, whenever *α*_1_ *>* 0, the monoclonal equilibrium *E*_1_ not only exists, but it is also globally asymptotically stable within the subsystem involving only clone 1. Moreover, the equilibrium population satisfies 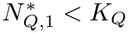 and 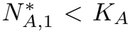, and, since clone 1 is the only surviving population at this equilibrium, the corresponding logistic factors are

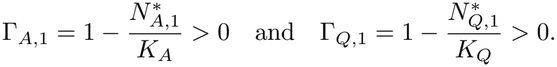

Throughout this section, we preserve the subscript 1 in the logistic factors to emphasize that they are evaluated at the monoclonal equilibrium of clone 1.

Let *F* : ℝ^2*n*^ → ℝ^2*n*^ be the vector field associated with (1), where *F*_2*i−*1_ and *F*_2*i*_ denote the right-hand sides of the equations for 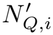 and 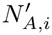, respectively. Evaluating the Jacobian of *F* at *E*_1_, we obtain an upper triangular block matrix of the form

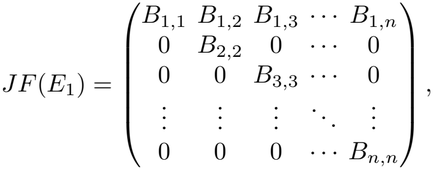

where *B*_*j,k*_ denotes the 2 × 2 block of partial derivatives of (*F*_2*j−*1_, *F*_2*j*_) with respect to the variables (*N*_*Q,k*_, *N*_*A,k*_). The block *B*_1,1_ corresponds to the linearized dynamics of the resident clone around its own homeostatic equilibrium, while each block *B*_*j,j*_ with *j*≠ 1 describes the linearized dynamics of an invading clone *j* in the environment shaped by clone 1 at equilibrium.

Now, since the Jacobian *JF* (*E*_1_) has an upper triangular block structure, its eigenvalues are given precisely by the union of the eigenvalues of the diagonal blocks *B*_*j,j*_ .

As already mentioned, the single-clone equilibrium *E*_1_ is globally asymptotically stable in the invariant subsystem, with *B*_1,1_ having eigenvalues with negative real parts (Harnisch et al. 2026). Therefore, the stability of *E*_1_ in the full system is completely determined by the competitive dynamics described by the invasion blocks *B*_*j,j*_, *j*≠ 1.

Let *λ*_*j*,1_ and *λ*_*j*,2_ be the eigenvalues of the block *B*_*j,j*_. Recall that

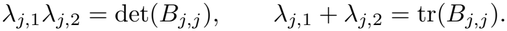

Since

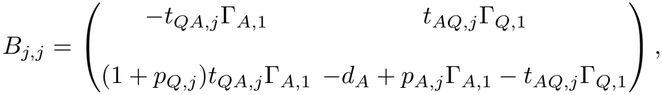

its trace is given by

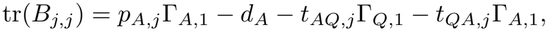

and its determinant by

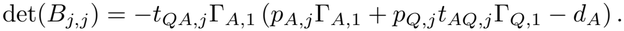

Now, since *t*_*QA,j*_ *>* 0 and Γ_*A*,1_ *>* 0, the sign of det(*B*_*j,j*_) is opposite to the sign of

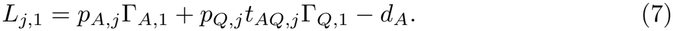

We define this number as the *invasion fitness* of clone *j* against clone 1. Notice that *L*_*j*,1_ is precisely the expression for the fitness of clone *j, α*_*j*_ = *p*_*A,j*_ + *p*_*Q,j*_*t*_*AQ,j*_ − *d*_*A*_, but weighting the proliferation terms according to the remaining space after clone 1 reaches homeostasis. In this sense, we can interpret this parameter as an effective fitness of clone *j* in the environment shaped by clone 1.

Now, if *L*_*j*,1_ *>* 0, then det(*B*_*j,j*_) *<* 0, so the eigenvalues of *B*_*j,j*_ have opposite signs. This implies that *E*_1_ is an unstable equilibrium, and we say that the single-clone equilibrium *E*_1_ is susceptible to invasion by clone *j*.

On the other hand, if *L*_*j*,1_ *<* 0, then det(*B*_*j,j*_) *>* 0, so both eigenvalues have real parts with the same sign. Moreover, since Γ_*A*,1_ *>* 0 and Γ_*Q*,1_ *>* 0, it follows that

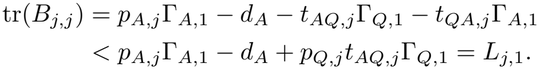

Hence, if *L*_*j*,1_ *<* 0, then tr(*B*_*j,j*_) *<* 0, so both eigenvalues have negative real parts. This implies that, for the subsystem involving only clones 1 and *j*, the single-clone equilibrium *E*_1_ is asymptotically stable, i.e., clone 1 can resist invasions by clone *j*.

Through analogous computations for the other single-clone equilibria, we conclude that a given clone *j* can invade the single-clone equilibrium of another clone *i* whenever *L*_*j,i*_ *>* 0. Conversely, if *L*_*j,i*_ *<* 0, then clone *i* can resist the invasions of clone *j*. Biologically, this invasion criterion can be interpreted as follows: *a clone is able to invade an environment dominated by another clone if, under the remaining available space, its proliferative contribution exceeds the combined effects of differentiation and death*.

Interestingly, this condition is not determined by the absolute fitness of the competing clones. Instead, invasion depends on the ability of a clone to exploit the space left unoccupied by the resident population. In particular, a clone with lower fitness but that more efficiently exploits the available capacity in both compartments may successfully invade, and potentially dominate over a fitter clone whose proliferation strategy concentrates too much on a single compartment. For instance, if clone 1 mainly occupies the active compartment (Γ_*A*,1_ ≈ 0) while leaving substantial space in the quiescent compartment (Γ_*Q*,1_ ≈ 1) then a competing clone *j* that better exploits the quiescent compartment through quiescence-dependent proliferation may successfully invade *E*_1_ and coexist (Figure 2A) or even dominate the hematopoietic system (Figure 2B), even if its overall fitness in isolation is lower than that of the resident clone.

**Fig. 2.**
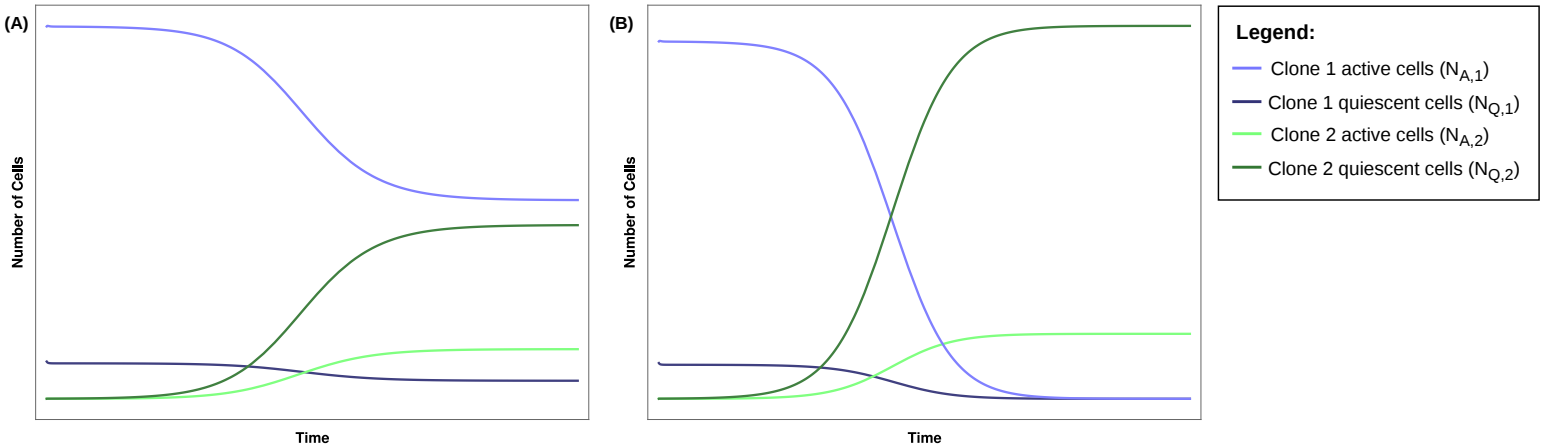
Example of invasion of a less fit clone. The panels show the number of cells of two clones in the active and quiescent compartment. Although clone 2 has a lower fitness than clone 1 (*α*_1_ = 0.1; *α*_2_ = 0.01), it leverages the space left unoccupied by clone 1 to establish itself and coexist (A) or dominate the environment (B). The model parameters for each clone are shown in Table B1.

A useful identity follows from the equilibrium conditions of *E*_*i*_. From 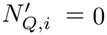 we have 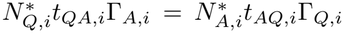, which, substituted into 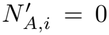, gives *d*_*A*_ = *p*_*A,i*_Γ_*A,i*_ + *p*_*Q,i*_*t*_*AQ,i*_Γ_*Q,i*_. Substituting this identity into the equation of *L*_*j,i*_ and grouping the terms yields

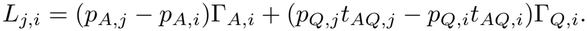

An immediate consequence of this expression is that if all clones rely on a single proliferation mechanism, i.e., *p*_*Q,i*_ = 0 for all *i*, or *p*_*A,i*_ = 0 for all *i*, then *L*_*j,i*_ = (*p*_*A,j*_ − *p*_*A,i*_)Γ_*A,i*_ or *L*_*j,i*_ = (*p*_*Q,j*_*t*_*AQ,j*_ − *p*_*Q,i*_*t*_*AQ,i*_)Γ_*Q,i*_, respectively. Hence, mutual invasibility and bistability are then impossible, and we recover the competitive exclusion found by Harnisch et al. (2026) for the Hoffmann model (and its analogue for the reduced Pedersen model). Coexistence and bistability are thus genuinely new features arising from the combination of both mechanisms.

Further manipulation of this expression allows us to make the relationship between invasion fitness and compartment occupancy more explicit. Precisely, by summing and subtracting the remaining terms of *α*_*i*_ and *α*_*j*_ of the niche-depending proliferation part of *L*_*j,i*_ we get to

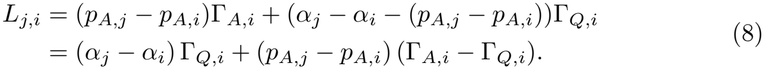

The first term in this equation quantifies a pure fitness difference effect, while the second couples the difference in quiescence-independent strategy to the asymmetry in free space left by the resident. Writing 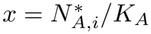 and 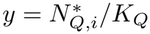, the condition 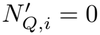 reads 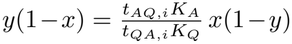. Subtracting *x*(1− *y*) from both sides yields

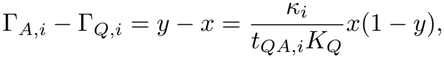

where

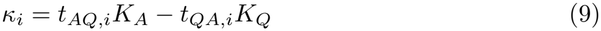

is the niche affinity of clone *i* and measures the net tendency of clone *i* to deactivate and remain in the quiescent state rather than to activate and remain in the active state (a positive value of *κ*_*i*_ indicates a bias toward staying in the quiescent compartment, while a negative value reflects a tendency to remain active). Now, since 0 *< x, y <* 1 by (6), it follows that sign(Γ_*A,i*_ − Γ_*Q,i*_) = sign(*κ*_*i*_).

Particularly, for clones with equal fitness, it follows that sign(*L*_*j,i*_) = sign ((*p*_*A,j*_ − *p*_*A,i*_) *κ*_*i*_). Thus, a clone relying more on quiescence-independent proliferation invades a resident with high niche affinity, whereas a clone relying more on quiescence-dependent proliferation invades a resident with low niche affinity.

The invasion analysis carried out here naturally suggests four qualitatively distinct scenarios for two competing clones, *i* and *j*: (i) clone *i* can invade the monoclonal equilibrium of *j*, but not conversely; (ii) clone *j* can invade that of *i*, but not conversely; (iii) neither clone can invade the other; or (iv) both clones can successfully invade. In cases (i) and (ii), the clone that can invade replaces the resident: small introductions of the non-invading clone vanish, whereas small introductions of the invading clone grow and, in the absence of additional competitors, exclude the resident. In case (iii), both monoclonal equilibria are locally stable, so small introductions of either clone vanish; larger introductions, however, may displace the resident, and the long-term outcome depends on the initial composition (bistability).

The fourth scenario, in which both clones can invade the other’s equilibrium, is considerably more interesting. With two clones only, the mutual invasibility excludes the possibility of the extinction of either clone and, consequently, suggests the presence of a coexistence structure in the system. In principle, the asymptotic dynamics of such a high-dimensional nonlinear system need not be simple: trajectories may converge to one or several coexistence equilibria, approach periodic orbits, or exhibit more intricate invariant sets. Despite these theoretical possibilities, throughout our numerical investigations (see Section 4) we consistently observed a remarkably simple outcome: whenever two clones were mutually invasive, all simulated trajectories converged to a unique coexistence equilibrium. These numerical results suggest, then, that complementary proliferative strategies promote long-term coexistence rather than competitive exclusion.

### 3.2 Coexistence Equilibria with Neutral Affinity

As established in subsection 3.1, the competitive dynamics of system (1) depends strongly on how different clones exploit the space in the different compartments. In this section, we remove this factor and analyze the system dynamics under the assumption that all clones exhibit *neutral niche affinity*, that is, neither compartment is favored over the other.

Remember that the niche affinity *κ*_*i*_ of a clone (eq. (9)) quantifies the net tendency of clone *i* to deactivate and remain in the quiescent state. In the neutral affinity scenario neither compartment is intrinsically favored, so transitions between compartments are balanced according to the capacities of the source compartments. Thus, under the neutrality assumption, i.e., *κ*_*i*_ = 0, we have *t*_*AQ,i*_*K*_*A*_ = *t*_*QA,i*_*K*_*Q*_, so transition rates satisfy

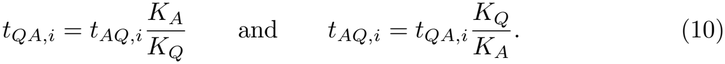

Substituting this identity in the equilibrium condition 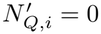 we have

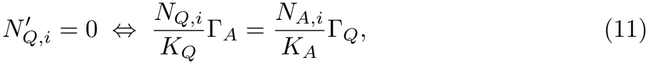

and summing (11) over all clones yields

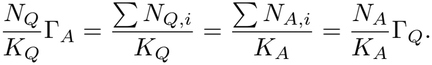

Since 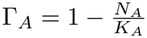 and 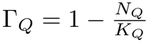, this identity implies that

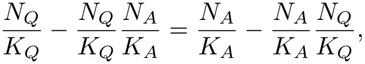

so *N*_*Q*_*/K*_*Q*_ = *N*_*A*_*/K*_*A*_ and, consequently, Γ_*A*_ = Γ_*Q*_. Substituting this relationship back into (11), we obtain, for each clone

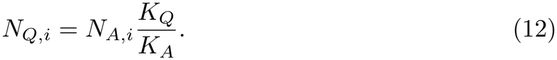

We now impose the equilibrium condition 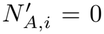. Using (12) along with (10), we obtain

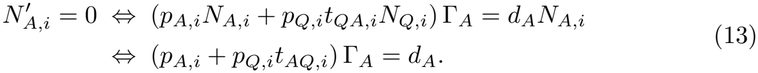

Rewriting this in terms of total population size gives

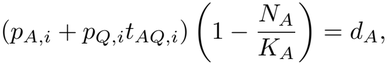

and therefore

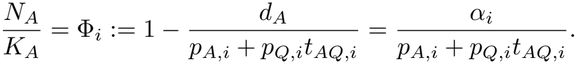

We define the parameter Φ_*i*_ as the *proliferation efficiency* of clone *i*. Since Φ_*i*_ = 1 − 1*/R*_0,*i*_ (recall (4)), it increases with the basic reproduction number of the clone and, under neutral affinity, it equals the equilibrium occupancy fraction of both compartments, *N*_*A*_*/K*_*A*_ = *N*_*Q*_*/K*_*Q*_ = Φ_*i*_.

The above evaluations show that in order to have full coexistence equilibrium we must have Φ_*i*_ = *N*_*A*_*/K*_*A*_. However, since *N*_*A*_ = ∑_*i*_ *N*_*A,i*_ is common to all clones and this identity must hold for every *i*, full coexistence equilibria can exist only if Φ_*i*_ = Φ, that is, if *p*_*A,i*_ +*p*_*Q,i*_*t*_*AQ,i*_ is constant. Consequently, as *d*_*A*_ is also common to all clones, this is equivalent to requiring that all clones share the fitness *α*_*i*_ = *α*.

When this condition is satisfied, the set of coexistence equilibria is given by

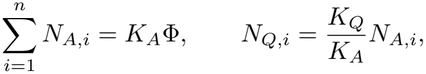

which defines a simplex in 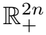. In the particular case of two competing clones, this is precisely the line

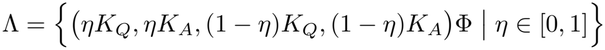

in ℝ^4^.

More generally, if only a subset of clones shares the same fitness, then coexistence is possible within that subset, while if all clones have distinct fitness values, then no coexistence equilibria exist, and only the single-clone equilibria remain (see subsection 3.3 below).

Biologically, the above result indicates that when all clones have identical fitness and neutral niche affinity, no clone possesses a dominant advantage, leading to the emergence of coexistence equilibria. Nevertheless, the existence of coexistence does not imply the absence of selection. As we shall see in the following sections, different environmental conditions may favor some equilibrium compositions over others. Thus, even when all clones persist in the long term, the relative abundance of each clone may still be shaped by the selective pressures acting on the system.

### 3.3 Invasion Dynamics with Neutral Affinity

Finally, we study the dynamics in the scenario where all clones have distinct fitness, but they all have neutral niche affinity. As established in the previous subsection, the only nontrivial equilibria in this case are the single-clone equilibria *E*_*i*_. Therefore, we resort to analyzing the invasion dynamics as we did in Section 3.1.

At the equilibrium 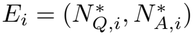, only clone *i* is present, so we define

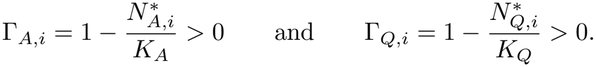

As shown in (11), 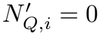 implies

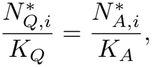

so, once again, Γ_*A,i*_ = Γ_*Q,i*_.

As shown in (13), this identity applied to 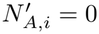 leads to

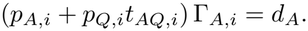

It follows that the invasion fitness of clone *j* in the environment defined by clone *i* is given by

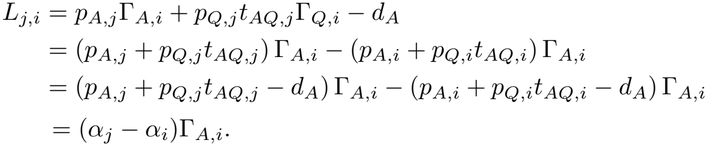

Since Γ_*A,i*_ *>* 0, the sign of *L*_*j,i*_ is determined entirely by the difference *α*_*j*_ − *α*_*i*_. Therefore, clone *j* can invade the equilibrium of clone *i* if and only if it has strictly higher fitness.

This shows that, under neutral niche affinity, the compartmental structure does not affect competitive outcomes: selection acts solely through the effective fitness parameter *α*_*i*_. In particular, if a clone *i* has maximal fitness, it cannot be invaded by any other clone, while it can invade all others and, consequently, *E*_*i*_ is the only asymptotically stable equilibrium of the system.

This observation is again consistent with the idea that competitive interactions are shaped by how the strategies of different clones complement one another: since in the neutral-affinity setting no clone favors any particular compartment, competition is driven solely by how well these clones exploit these compartments. In this case, the clone with the highest fitness always outcompetes the others, eventually becoming the sole surviving population.

We conclude this theoretical analysis by summarizing the possible competitive outcomes for two interacting clones. In the general setting, invasion is governed by the sign of the *invasion fitness*: a clone can establish itself precisely when it is able to exploit ecological opportunities left unoccupied by the resident clone (positive invasion fitness). Consequently, long-term persistence is determined not only by intrinsic proliferative capacity, but also by the degree to which the invader clone complements the occupation tendencies of the native clone.

In contrast, under the assumption of neutral niche affinity, the compartments are always similarly exploited, so competitive success is dictated exclusively by the clones’ fitness: the clone with the larger fitness dominates its competitor, and, when all clones have equal fitness, we observe a line of coexistence equilibria. As we shall see in the next section, however, the notion of proliferative strategy remains highly relevant even in this case: when coexistence occurs (equal fitness), the trajectories still generally converge to clonal compositions in which the clone that is better suited to the underlying scenario occupies a larger fraction of the population.

## 4 Numerical Results

We now turn to the numerical investigation of the dynamics of (1). Throughout this section, we consider a population composed of two competing clones with identical fitness *α*, but distinct proliferation strategies. Clone 1 (the *QI-biased clone*) relies predominantly on quiescence-independent proliferation, which accounts for 90% of its total proliferative output. In contrast, clone 2 (the *QD-biased clone*) relies predominantly on quiescence-dependent proliferation, which accounts for 90% of its total proliferative output. Biologically, the hypothesis that both clones have the same fitness translates into saying that, although the clones adopt different proliferation mechanisms, neither is intrinsically superior to the other in terms of proliferative outcomes: both clones have the same basic reproduction number *R*_0_.

While this system evolves in the four-dimensional space (*N*_*Q*,1_, *N*_*A*,1_, *N*_*Q*,2_, *N*_*A*,2_) we project, for visualization purposes, the trajectories onto the plane of total clone sizes, (*N*_1_, *N*_2_), where

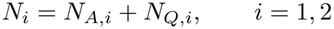

is the size of clone *i*.

It is important to emphasize that trajectories in the (*N*_1_, *N*_2_) plane are not orbits of the dynamical system, but rather projections of these orbits evolving in the full four-dimensional state space. Consequently, states with identical total clone sizes may correspond to different underlying compositions of active and quiescent cells and therefore evolve differently (Figure 3). To remove this ambiguity and ensure that comparisons between trajectories reflect differences in clone abundance rather than differences in compartment occupancy, we standardize the initial conditions by distributing each clone between the two compartments according to their capacities. Specifically, for *i* = 1, 2, we always choose initial conditions for which

**Fig. 3.**
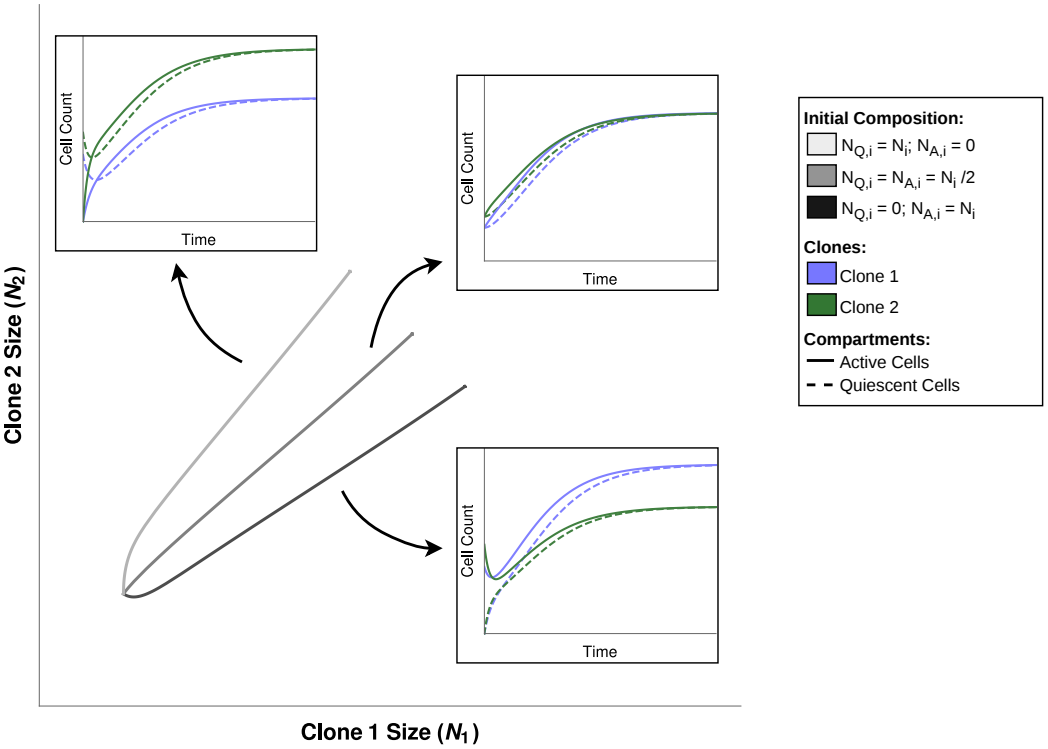
Projected trajectories of the two-clone unified model in the (*N*_1_, *N*_2_) plane. The three trajectories correspond to identical initial total clone sizes but different distributions between the active and quiescent compartments. In the light-gray trajectory, both clones initially consist entirely of quiescent cells; in the dark-gray trajectory, each clone is equally divided between active and quiescent cells; and in the black trajectory, both clones initially consist entirely of active cells. Although all trajectories start from the same point in the (*N*_1_, *N*_2_) plane, they arise from different clonal compositions in ℝ^4^ and, consequently, evolve in different projected paths. The model parameters for each trajectory are shown in Table B2.

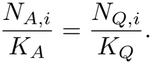

### 4.1 Contextual Advantages of Proliferative Strategies

We start our exploration assuming that not only the clones have the same fitness (*α*_*i*_ = *α*), but they also have neutral niche affinity (*κ*_*i*_ = 0). As derived in Section 3.2, in this scenario the set of nontrivial equilibria is given by the line

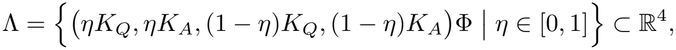

where

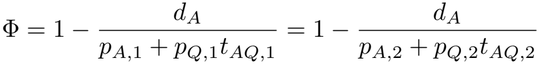

is the proliferation efficiency of the clones, which is the same since both clones have the same fitness.

In this simplified setting, we consider two distinct dynamical scenarios. First, in the *population growth* scenario, the system is initialized at *ρ* = 5% of the equilibrium population size. We therefore choose, for this scenario, initial conditions that lie on the scaled equilibrium line

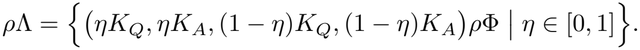

We then study a *population decline* scenario, mimicking a stress or treatment perturbation of the system. For this scenario, we initialize the system on the equilibrium line Λ, and then increase the death-differentiation rate *d*_*A*_ maintaining a positive fitness. This parameter change reduces the equilibrium population size while preserving the existence of an equilibrium line 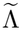 with a lower population size compared to the initial one. Note that the initial conditions lie on the pre-perturbation equilibrium line (Φ = 0.8; Table B3), whereas 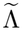 corresponds to a lesser fit population equilibrium line 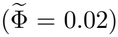. Since *d*_*A*_ and the cytotoxic kill rate *c* of Harnisch et al. (2026) enter the model only through the sum *d*_*A*_ + *c*, this scenario is equivalent to a constant cytotoxic treatment.

For each scenario, we investigate the asymptotic dynamics over a broad range of initial clonal conditions. Specifically, we sample *N* = 1, 000 equally spaced points along the corresponding initial-condition line by taking

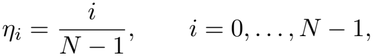

and initializing the system at

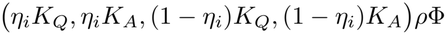

for the population growth scenario, and

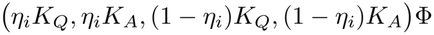

for the population decline scenario. Thus, in every simulation the total population size is fixed by the chosen scenario, while the initial fraction of the QI-biased clone, determined by *η*_*i*_, varies uniformly from 0 to 1.

Each initial condition is then evolved until the system approaches the corresponding equilibrium line. We summarize the aggregated results of all simulations in three complementary visualizations (see Figure 4):

**Fig. 4.**
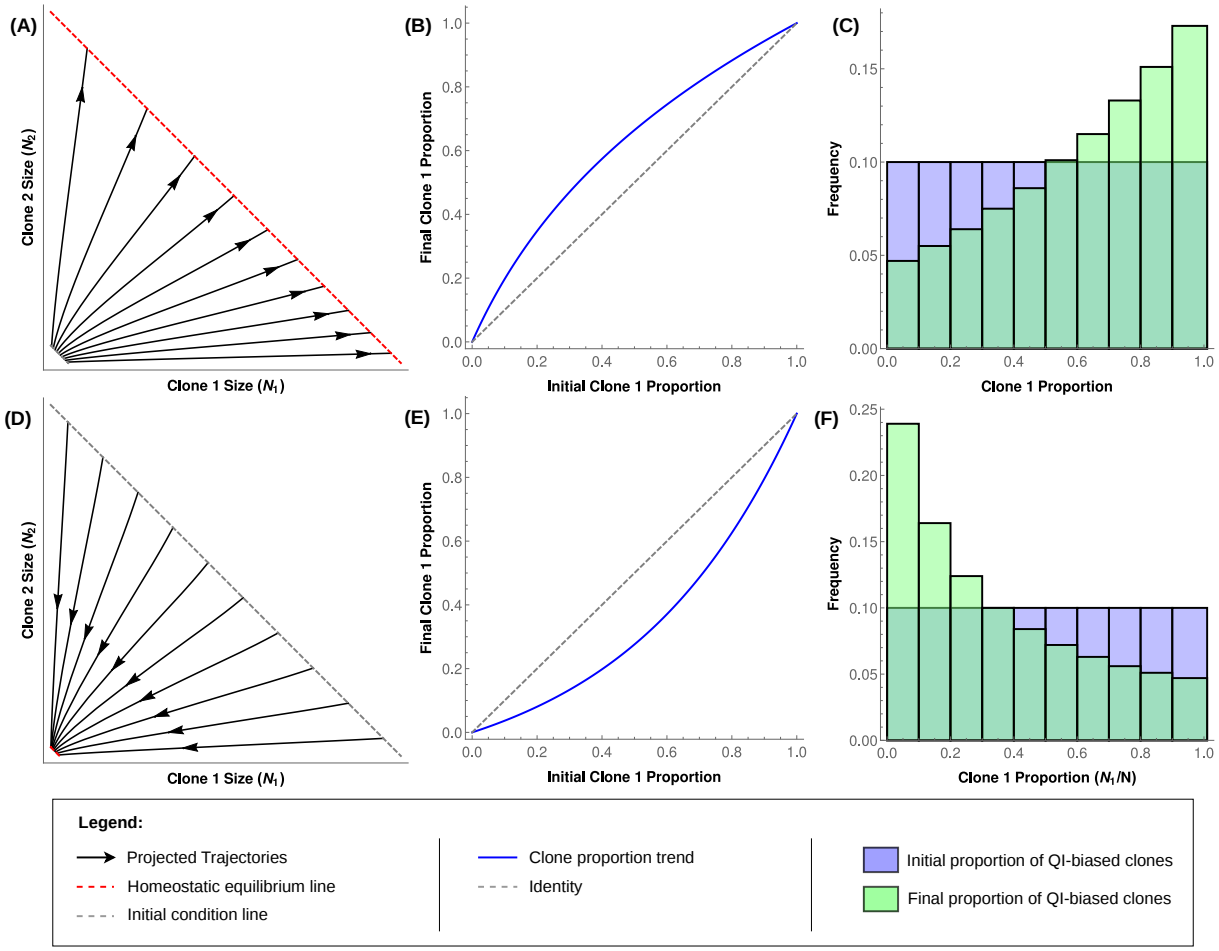
Dynamics of neutral-affinity clones in population growth (A-C) and decline (D-F). Both clones have the same fitness, but opposite proliferation strategies: Clone 1 (*QI-biased clone*) relies mostly on quiescence-independent proliferation, while clone 2 (*QD-biased clone*) relies mostly on quiescence-dependent proliferation (see Table B3 for clones parameters). **(A**,**D)** Unified model trajectories projected onto the (*N*_1_, *N*_2_) plane. Although all trajectories converge to the coexistence equilibrium line (dashed red line), the final proportion of the clones is not, in general, the same as their initial proportion. **(B**,**E)** Curve plot of the initial proportion of clone 1 versus its final proportion in the homeostatic equilibrium. Points above the identity line (dashed gray line) indicate an increase of the QI-biased clone proportion, while points below the identity line indicate a relative expansion of the QD-biased clone. **(C**,**F)** Histograms of the distribution of clone 1 proportions across all simulations for the initial samples (blue) and after dynamical convergence (green). Distributions concentrated toward the left indicate an overall decrease of the QI-biased clone, while distributions concentrated toward the right indicate an overall increase of the QI-biased clone.

(A, D) A subset of the trajectories projected onto the (*N*_1_, *N*_2_) plane, illustrating the flow of the dynamics and the homeostatic equilibrium approached from different initial conditions.

(B, E) A curve plot of the initial proportion of clone 1 versus its final proportion in the homeostatic equilibrium. This representation reveals how the initial clonal composition influences the asymptotic outcome and, in particular, whether the system preserves, amplifies, or decreases the presence of each clone: points lying above the identity line indicate that the QI-biased clone increases its share of the total population over time, whereas points below the identity line indicate that clone 1 loses relative abundance to clone 2.

(C, F) Histograms of the distribution of clone 1 proportions across all simulations, shown both for the initial samples and after each simulation convergence. These distributions complement the curve plots by showing how the dynamics reshape the overall distribution of clonal compositions: final distributions concentrated toward the left indicate an overall loss of relative abundance of the QI-biased clone, whereas distributions concentrated toward the right indicate a relative increase of those cells in the population.

An immediate observation we can make regarding both the population growth and decline dynamics is that, regardless of the initial condition, the dynamical trajectories converge toward the equilibrium line of the respective systems (red dashed line in Figure 4A and D). However, although the long-term outcome is the clones’ coexistence, the relative abundance of the two clones is generally not preserved. Instead we observe that, despite the coexistence, there is still a selective pressure that favors one clone over the other depending on the scenario.

Namely, in the population *growth scenario* we consistently observe an increase in the frequency of the QI-biased clone over the QD-biased one meaning that, while both clones do coexist, the growth phase itself favors the proliferation strategy that relies predominantly on quiescence-independent proliferation. Conversely, in the *decline scenario*, the QD-biased clone becomes relatively more successful so, while both clones still survive at a lower population, an increase in the death-differentiation rate favors the clone whose proliferation mainly requires prior passage through quiescence.

Notably, these numerical results are consistent with the underlying biological intuition behind these scenarios: during population expansion, the active compartment provides abundant opportunities for proliferation and, since the QI-biased clone can proliferate directly within this compartment, it immediately benefits from the increased availability of space and resources. On the contrary, since differentiation and death events occur only in the active compartment, increasing the rate at which these events occur penalizes cells that divide while residing in this compartment and, consequently, quiescence-dependent proliferation becomes an advantageous strategy in the stress scenario.

This advantage can be quantified from the linearization at *E*_0_, where the clones decouple. Although *α* determines the sign of the initial growth rate, its magnitude is given by the dominant eigenvalue of *J* (*E*_0_),

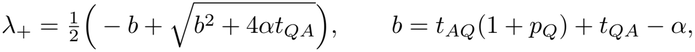

which, for fixed *α, t*_*AQ*_ and *t*_*QA*_, decreases with *p*_*Q*_. For the parameters in Table B3, *λ*_+_ ≈ 0.23 for the QI-biased clone and *λ*_+_ ≈ 0.16 for the QD-biased clone. This is the multiclonal counterpart of the trade-off between expansion speed and persistence under therapy shown for a single clone in Harnisch et al. (2026, Fig. 6).

### 4.2 Contextual Advantages with Non-neutral Affinities

The results of the previous section showed that, even when niche affinity is neutral, different proliferation strategies may be favored depending on the environmental context. When niche affinities differ between clones, an additional layer of selection emerges. As discussed in Section 3.1, the ability of one clone to invade another depends not only on its fitness, but also on how effectively it can exploit the compartment vacated by the resident clone. Consequently, when clone affinities are not neutral, selection is no longer determined solely by where proliferation occurs, but also by how each clone distributes itself between the quiescent and active compartments.

To investigate this interplay, we still consider two clones with identical fitness and opposite proliferation strategies, but now allow their niche affinities to vary. An important qualitative change introduced by non-neutral affinities is that the coexistence line of equilibria no longer exists, and is replaced by isolated equilibrium points whose stability depends on the complementarity between proliferation strategy and niche affinity. An interesting consequence observed after this change is that now the long-term outcome of the system is no longer determined by whether the system is initialized in a growth or stress regime, but rather by how effectively each clone exploits the compartment space left by its competitor. We therefore focus on the population growth scenario, which already captures the qualitative outcomes of the dynamics.

Once again, we investigate the long-term dynamics of our system by sampling a standardized set of initial conditions. Although the coexistence equilibrium line no longer exists when the clones have different niche affinities, the proliferation efficiency Φ remains equal for both clones, since they have the same fitness. Therefore, we maintain the same family of initial conditions used in the neutral affinity case. Specifically, for each scenario considered here we sample *N* = 1, 000 initial conditions on the line *ρ*Λ with *ρ* = 5%.

For each clone, we consider three possible affinity regimes: *low niche affinity* (*κ*_*i*_ *<* 0), obtained by setting *t*_*QA,i*_*K*_*Q*_ = 1.5 *t*_*AQ,i*_*K*_*A*_, *neutral niche affinity* (*κ*_*i*_ = 0), corresponding to *t*_*QA,i*_*K*_*Q*_ = *t*_*AQ,i*_*K*_*A*_, and *high niche affinity* (*κ*_*i*_ *>* 0), obtained by setting *t*_*QA,i*_*K*_*Q*_ = 0.5 *t*_*AQ,i*_*K*_*A*_. Since each clone can independently have any of these three affinities, we consider here nine combinations of niche affinities.

For each of these scenarios, we primarily illustrate the model dynamics through the trajectories in the projected (*N*_1_, *N*_2_) plane, complemented by histograms of the final clone proportions (Figure 5). Notably, in all scenarios except the neutral-affinity case discussed in the previous section (panel E), the coexistence equilibrium line is replaced by a finite set of isolated equilibrium points, each with its own basin of attraction. Consequently, the mapping between the initial and final proportions of clone 1 becomes a piecewise constant function, with each plateau corresponding to the basin of attraction of a distinct equilibrium point. Since this representation provides little additional insight, we omit these curves. In panels B, D, F and H, one of the clones has neutral affinity, so the invasion fitness against it vanishes (*L*_*j,i*_ = 0 by (8)) and the outcome is decided by nonlinear terms.

**Fig. 5.**
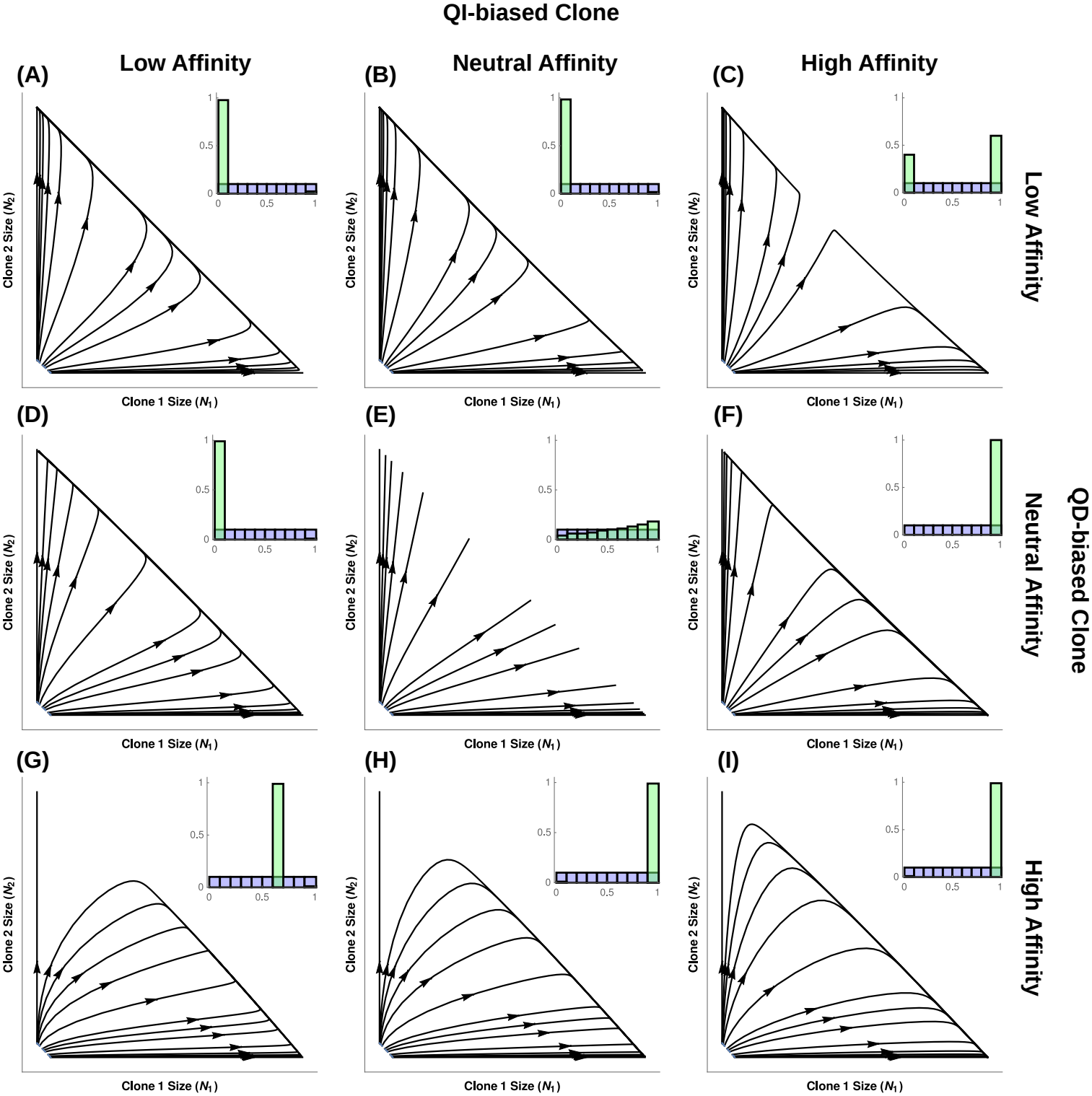
Dynamics of two clones under different combinations of niche affinities. Both clones have the same fitness, but opposite proliferation strategies: Clone 1 (*QI-biased clone*) relies mostly on quiescence-independent proliferation, while clone 2 (*QD-biased clone*) relies mostly on quiescence-dependent proliferation. Rows correspond to the affinity of the QD-biased clone (low, neutral, and high from top to bottom), while columns correspond to the affinity of the QI-biased clone (low, neutral, and high from left to right). In each panel, trajectories are shown in the *N*_1_, *N*_2_ plane. Accompanying histograms show the distribution of the QI-biased clone frequencies among simulated initial conditions (blue) and after convergence to equilibrium (green). The parameters for each scenario are shown in Table B4.

When both clones have low niche affinity (Figure 5A), cells preferentially occupy the active compartment, leaving the quiescent compartment largely unoccupied. Although, as in the neutral-affinity case, the QI-biased clone initially expands more rapidly, we observe that the QD-biased clone consistently dominates in the long run. Indeed, because it couples its proliferation to passages through quiescence, this clone is better suited to exploit the space left available in the quiescent compartment by the generally low-affinity population and, consequently, the QD-biased clone gains a selective advantage and ultimately reaches fixation.

Conversely, when both clones have high niche affinity (Figure 5I), most cells remain quiescent, leaving the active compartment relatively empty. In this case, even though the QD-biased clone initially benefits from residence in the quiescent compartment, the QI-biased clone is better able to exploit the available space in the active compartment, where its proliferation predominantly occurs. Consequently, it gradually establishes its population within this underutilized compartment and ultimately dominates the environment.

The scenarios in which one of the clones has neutral affinity further reinforce that the decisive factor here is not the affinity of either clone in isolation, but rather the ability to leverage the space left in the compartments by the general population. When the population leaves the quiescent compartment relatively underoccupied (Figures 5B and D), the QD-biased clone gains an advantage since its proliferation is coupled to passage through quiescence. In contrast, when the active compartment is the less occupied (Figures 5F and H), the QI-biased clone is favored since it can more effectively exploit low occupancy of that compartment.

More interesting behaviors emerge when the clones have opposite niche affinities. If the QI-biased clone has high niche affinity while the QD-biased clone has low niche affinity (Figure 5C), the system exhibits bistability. In this configuration, each clone is most efficient in the compartment that it occupies less frequently: the QI-biased clone is highly efficient in the active compartment but tends to remain quiescent, whereas the QD-biased clone relies on quiescence-dependent proliferation but spends comparatively less time in the quiescent state. As a result, neither clone can invade the equilibrium established by the other, and the long-term outcome depends on the initial conditions.

In contrast, when the QI-biased clone has low niche affinity and the QD-biased clone has high niche affinity (Figure 5G), a stable coexistence regime emerges. Here, each clone preferentially occupies the compartment in which its proliferative strategy is most effective: the QI-biased clone primarily resides in the active compartment, while the QD-biased clone remains preferentially quiescent. Consequently, both single-clone equilibria leave unoccupied space in the compartment preferred by the other clone, leading to a successful establishment of both clones in the environment.

These outcomes agree with (8): since both clones have equal fitness and *p*_*A*,1_ *> p*_*A*,2_, *L*_1,2_ has the sign of *κ*_2_ and *L*_2,1_ the sign of −*κ*_1_. Hence the QI-biased clone invades if and only if the QD-biased resident has high niche affinity, and the QD-biased clone invades if and only if the QI-biased resident has low niche affinity, which reproduces panels A, C, G and I.

### 4.3 Stochastic Dynamics and Fixation Probabilities

Finally, we explore in this section the effect of introducing stochasticity into the growth scenario with neutral niche affinity studied before. In mathematical biology, stochastic models are especially relevant when studying long-term generational effects where the accumulation of random events can significantly alter the system’s behavior and lead to outcomes that deterministic models would not predict. We use here the stochastic version of the unified model introduced in Vilela et al. (2026).

In this stochastic model each cell individually performs an action (proliferation, differentiation, activation or deactivation) with a probability proportional to the rate of the corresponding event in the deterministic model. Naturally, quiescence-dependent division may accompany an activation with the same probability *p*_*Q,i*_ as in the deterministic model. As discussed in Vilela et al. (2026), the average behavior of the stochastic system remains close to the deterministic trajectory over arbitrarily long time intervals by considering increasingly large populations (see Appendix A). In this sense, the deterministic model can be viewed as the large-population limit of the stochastic process.

However, an important aspect that sets the deterministic and the stochastic models apart is the eventual *convergence to monoclonality*. This is a common effect of stochasticity in finite systems (Nåsell 2001; Ovaskainen and Meerson 2010; Klein and Simons 2011; Méléard and Villemonais 2012), where even when the system remains in equilibrium over a long time, it eventually gets absorbed by some set of absorbing states. In the case of our model, even though the clones coexist over a long period, all trajectories eventually get absorbed in a single clone state (Figure 6).

**Fig. 6.**
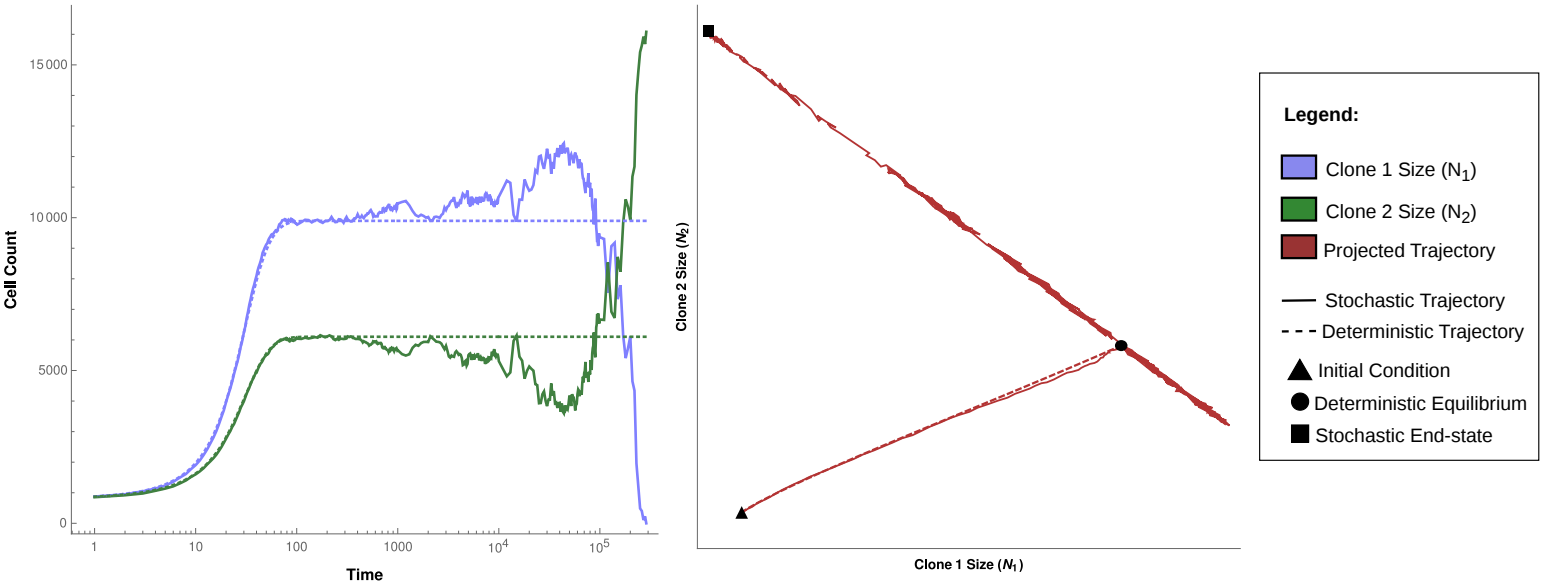
Comparison between deterministic and stochastic dynamics for two competing clones with identical fitness and neutral niche affinity. Although both dynamics remain close over a long period, the stochastic trajectory eventually gets absorbed by a single-clone equilibrium. The parameters used in the simulation can be found in Table B5. Simulation starts with 400 cells of each clone in each compartment.

Similar to the deterministic analysis presented in subsection 4.1, we investigate how the initial clonal composition influences the outcome of the population growth dynamics for two clones with the same fitness and neutral niche affinity, but different proliferation strategies. Unlike in the deterministic model, however, for the stochastic model a single initial condition may give rise to different asymptotic outcomes due to stochastic fluctuations. Therefore, rather than sampling 1,000 initial conditions with a single run each, we consider a set of nine initial clonal compositions, with clone 1 initially comprising 10%, 20%, · · ·, 90% of the total population and, for each initial condition, we perform 200 independent stochastic simulations. We then study the stochastic dynamics by tracking the quartiles of the population distributions over time (Figure 7).

**Fig. 7.**
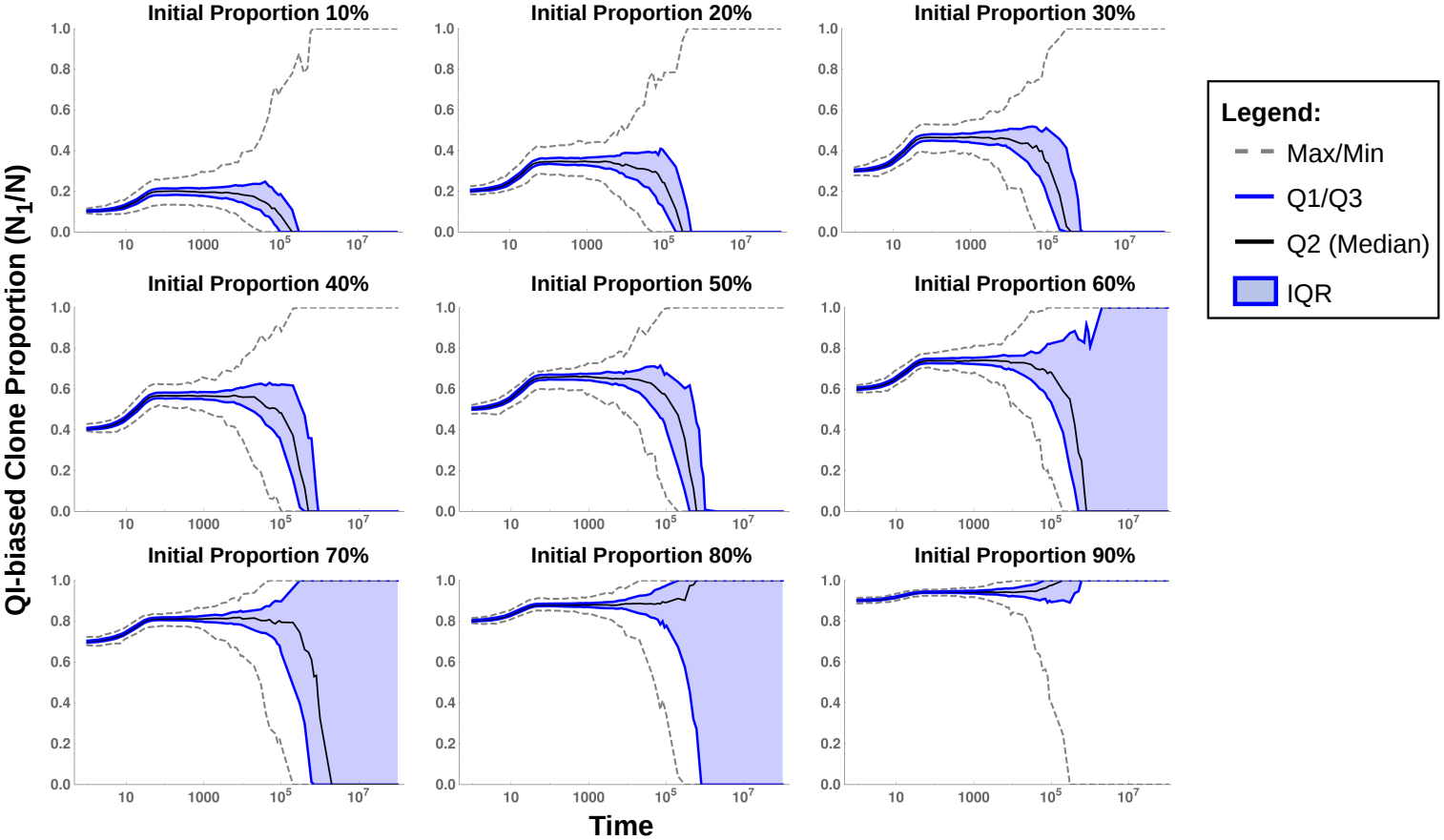
Trends of the stochastic dynamics on different initial conditions. Each panel shows summary statistics of the QI-biased clone proportion in the population over 200 simulations of the neutral-affinity population growth scenario starting with different proportions of that clone (10% to 90%). Dashed lines show the maximum and minimum proportions observed, blue lines show the 1st and 3rd quartile, with inter-quartile region colored in blue. The black lines show the median of each simulation set. The parameters used for the simulations can be found in Table B5.

As observed in the deterministic analysis, also in the stochastic simulation the QI-biased clone has a competitive advantage during the population growth. At first glance, we could expect that this advantage would translate into a preferential absorption by the single-clone equilibrium of the QI-biased clone but, surprisingly, the opposite outcome is observed: the clone that most frequently reaches fixation is not the QI-biased clone, but rather the QD-biased one. Indeed, this seems to be the case even when starting with a relatively large initial proportion of QI-biased cells in the population.

Biologically, this result indicates that, although quiescence-independent proliferation allows a clone to expand more rapidly, coupling divisions to passages through quiescence may confer a long-term persistence advantage. We note that, along the deterministic equilibrium line, both clones have the same per-capita birth, death and transition rates; the asymmetry therefore arises not from differences in average loss rates, but from how random events alter the active/quiescent composition of each clone, since in the QD-biased clone divisions occur upon activation. Similar noise-induced selection along neutral manifolds has been described in other degenerate birth–death systems (Parsons and Quince 2007; Lin et al. 2012; Constable et al. 2016).

We emphasize, however, that fixation typically occurs only after times exceeding 10^5^ days (∼ 300 years), which is far beyond the lifetime of a human organism. Consequently, the biological relevance of these results lies not in the fixation event itself, but in the persistence advantage it reveals. In particular, the stochastic simulations suggest that even though this strategy is less effective in early expansion phases, quiescence-dependent proliferation provides a mechanism for long-term clonal maintenance, which may become especially important in the presence of environmental perturbations, stress, or the introduction of new competing clones. Exploring these scenarios remains an important direction for future work.

## 5 Discussion

In this work, we investigated the Unified Model for hematopoietic stem cell clonal dynamics presented in Harnisch et al. (2026), focusing on how the interplay between fitness, proliferation strategies, and compartment affinities shape the long-term dynamics of this system. This model emerges from a series of mathematical models for the HSC dynamics that incorporate the bone-marrow niches as an essential part of the dynamics (Roeder and Loeffler 2002; Hoffmann et al. 2020; Pedersen et al. 2023), and it integrates two complementary views of stem cell proliferation: quiescence-independent proliferation, in which active cells divide without prior passage through quiescence, and quiescence-dependent proliferation, in which division requires prior passage through the quiescent state. By explicitly incorporating these different mechanisms, the model provides a framework for understanding how different proliferative strategies influence the long-term evolutionary outcomes.

Our formal analysis of the invasion dynamics in the multiclonal version of the model revealed that clonal success is not determined only by proliferative fitness, but also by how a clone’s characteristics complement the characteristics of the overall population.

Precisely, through the study of the dynamics around single clone equilibria, we showed that the ability of a clone to establish itself in the environment already dominated by a native clone depends on its capacity to expand within the gap left available by the resident. In this sense, invasion is governed by strategy complementarity rather than by fitness alone: a clone can successfully invade when its proliferation and compartmental affinity patterns allow it to take advantage of spaces underutilized by the resident clone.

In the particular case of neutral niche affinities, that is, where neither compartment is favored by any clone, competitive success does reduce to a purely fitness-driven process. Precisely, in this scenario, the model predicts long-term persistence only of the fittest clone, with coexistence restricted to clones of identical fitness. In this case we observe a simplex of coexistence equilibria within the biological state space.

Interestingly, our numerical investigations revealed that, despite the continuum of equilibrium states predicted by the analytical model, the convergence is highly context-dependent, with specific proliferative strategies being favored depending on the underlying scenario. Namely, when equally fit clones with neutral niche affinity expand into an underoccupied environment, convergence is biased toward equilibria predominantly composed of clones relying primarily on quiescence-independent proliferation, which are able to exploit the available space more rapidly. Conversely, under conditions of population contraction, strategies associated with quiescence-dependent proliferation were favored, since they reduce the exposure to differentiation and death processes that occur exclusively in the active compartment.

The investigation of scenarios with non-neutral niche affinities broadened this principle, suggesting that long-term evolutionary success depends not only on the initial state of the system, but also on the compartment affinities of the population as a whole. Specifically, when simulating the dynamics of equally fit clones differing in both proliferative strategy and niche affinity, strategies associated with quiescence-dependent proliferation could become advantageous even during population growth, provided that the active compartment was predominantly occupied by the population as a whole. Conversely, quiescence-independent proliferation was favored when most cells resided in the quiescent state.

Turning to the stochastic formulation of the model reveals an additional layer in the interaction between proliferative strategies and the hematopoietic environment. Although the stochastic dynamics closely follow the deterministic trajectories over long time scales, the model fluctuations themselves ultimately drive the system to the fixation of a single clone even when, as in the neutral affinity scenario, the deterministic model predicts the coexistence of different clones. Moreover, in this setting, the selective advantages identified in the deterministic analysis do not necessarily translate into a greater probability of fixation. Precisely, although the QI-biased clones maintain a competitive advantage during the initial expansion phase under neutral niche affinity hypothesis, we observed that they are generally less likely to fixate than QD-biased clones, which frequently reached fixation even when starting at relatively low frequencies in our simulations. This observation suggests a trade-off between rapid expansion and long-term persistence: quiescence-independent proliferation allows faster expansion into empty environments, whereas coupling divisions to passages through quiescence appears to confer an advantage under demographic fluctuations.

Despite the analytical results obtained in this work, important questions remain open about the multi-clonal unified model. Namely, while our formal derivations characterize the local dynamics around single-clone equilibria and provide conditions governing clonal invasion, they do not fully describe the global dynamics of the model. In particular, even though all numerical simulations performed in this study converged to simple equilibria structures, we cannot exclude the existence of more complex invariant structures, such as limit cycles or other attracting sets, especially in systems comprising a larger number of competing clones. A complete characterization of the global dynamics therefore remains an important direction for future research.

Beyond the mathematical questions raised here, important extensions could further improve the descriptive power of this model. In particular, incorporating mechanisms such as spontaneous mutations or phenotypic plasticity would provide a more realistic description of the processes responsible for generating and maintaining clonal heterogeneity. From a clinical perspective, such extensions would also broaden the applicability of the model to questions involving the competition between healthy and malignant clones, treatment-induced selective pressures, and the emergence of therapeutic resistance. More generally, these developments may contribute to a deeper understanding of how interactions between stem cells and their microenvironment shape clonal evolution in both healthy and pathological hematopoiesis.

Nonetheless, the insights obtained in this work offer an important perspective on clonal evolution in structured hematopoietic populations. They suggest that, within complex multicompartment environments, evolutionary success depends less on maximizing proliferation than on effectively exploiting the ecological opportunities created by the surrounding population. From this perspective, niche-induced quiescence is not merely a protective state, but an active determinant of the course of clonal evolution.

## Statements and Declarations

### Funding

ACF was supported by Alexander von Humboldt Foundation and CNPq (312194/2026-9).

### Competing interests

The authors have no relevant financial or non-financial interests to disclose.

### Consent for publication

Not applicable.

### Data availability

Not applicable

### Materials availability

Not applicable

### Code availability

All code used in this paper is available at YGVilela/Unified-Model.

### Author contribution

**Yuri Garcia Vilela:** Software, Formal analysis, Writing - Original Draft, Writing - Review & Editing, Visualization. **Artur César Fassoni:** Conceptualization, Formal analysis, Writing - Review & Editing, Supervision.

## Appendix A Stochastic Model for HSC Dynamics

As described in Vilela et al. (2026), a discrete-time stochastic counterpart of the unified model for HSC dynamics can be obtained by updating the population state through probabilistic cellular events. Precisely, the stochastic model used here assigns to each individual cell a probability of performing each action, with probabilities proportional to the corresponding rates in the deterministic model.

To this end, we fix a base rate *β* satisfying

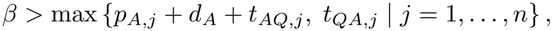

and define that an *active cell* of clone *i* may

- **proliferate** with probability *p*_*A,i*_Γ_*A*_*/β*;
- **differentiate** with probability *d*_*A*_*/β*;
- **deactivate** with probability *t*_*AQ,i*_Γ_*Q*_*/β*; while a *quiescent cell* of clone *i* may
- **activate** with probability (1 − *p*_*Q,i*_)*t*_*QA,i*_Γ_*A*_*/β*;
- **activate and proliferate simultaneously** with probability *p*_*Q,i*_*t*_*QA,i*_Γ_*A*_*/β*.

**Fig. A1.**
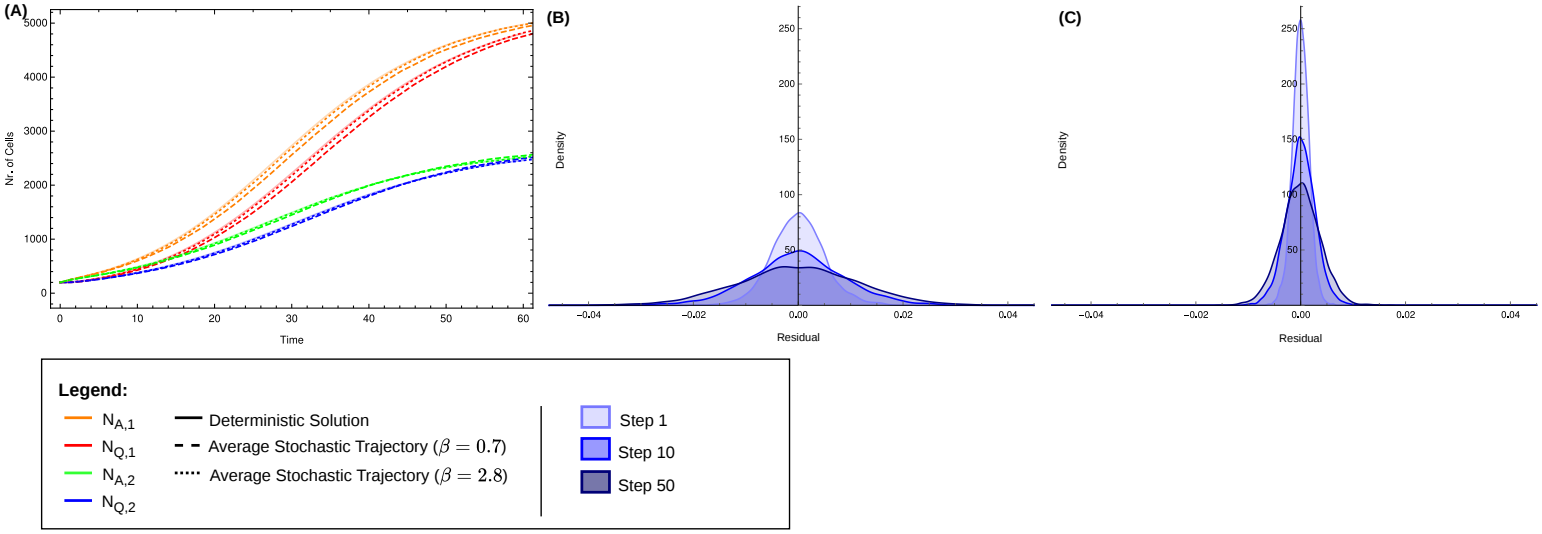
Dependence of the stochastic dynamics on the system size and base rate. **(A)** Average trajectory of 100 simulations of the stochastic model with base rate *β* = 0.7 (dashed) and *β* = 2.8 (dotted), along with the deterministic trajectory (solid). As the base rate increases, the average trajectory converges to the deterministic solution. **(B-C)** Approximated distribution of the differences between the deterministic solution and 1, 000 trajectories of the stochastic model started at the homeostatic equilibrium on step 1 (light blue), 10 (blue) and 50 (dark blue), with carrying capacities *K*_*A*_ = *K*_*Q*_ = 1, 000 (B) and *K*_*A*_ = *K*_*Q*_ = 10, 000 (C). As the system size increases, the stochastic trajectories remain close to the deterministic solution for longer periods.

One important feature of this stochastic definition is that as *β* and the system size increase, for instance, by increasing *K*_*A*_ and *K*_*Q*_, the average dynamics of this stochastic model remains arbitrarily close to the deterministic model for arbitrarily longer times. Precisely, conditional on the current state, the expected one-step increment of the stochastic dynamics with base rate *β* coincides with one step of the Euler method for the ODE with time step 1*/β*. In this sense, we say that the presented model is a stochastic counterpart for (1) (for further details, refer to Vilela (2025)). The dependence of the stochastic dynamics on the system size and base rate are illustrated in Figure A1.

This correspondence between the expected one-step increment and the Euler step provides a natural interpretation of the inverse of the base rate, *τ* = 1*/β*, as the time between successive updates of the stochastic process. If *τ* is chosen too small (equivalently, if *β* is too large), most iterations result in no cellular events, leading to unnecessary computational effort. Conversely, if *τ* is too large, multiple biological events are likely to occur within a single time step, violating the assumption that each cell undergoes at most one transition per iteration.

Since HSC dynamics typically evolve on timescales ranging from days to weeks (Wilson et al. 2008; Busch et al. 2015; Stiehl 2023; Takahashi et al. 2021), we set *β* = 1 for all stochastic simulations presented in the main text, corresponding to a time step of *τ* = 1 day, preserving a reasonable biological realism while avoiding an excessive number of empty iterations.

## Appendix B Simulation Parameters

In this section, we summarize the parameter values used in the numerical simulations presented throughout the paper. The stochastic simulations were performed using a custom Python implementation, and the deterministic simulations and all the figures were generated using a custom Mathematica notebook. Both codes are available in the GitHub repository YGVilela/Unified-Model.

**Table B1.** Parameters used in the simulations depicted in Figure 2.

| **Coexistence of a less fit clone (Figure 2A).** |  |  | **Dominance of a less fit clone (Figure 2B).** |  |  |
| Parameter | Clone 1 | Clone 2 | Parameter | Clone 1 | Clone 2 |
|---|---|---|---|---|---|
| *p<sub>A,i</sub>* | 0.2 | 0 | *p<sub>A,i</sub>* | 0.2 | 0 |
| *d<sub>A</sub>* | 0.1 |  | *d<sub>A</sub>* | 0.1 |  |
| *t<sub>AQ,i</sub>* | 0.01 | 0.11 | *t<sub>AQ,i</sub>* | 0.01 | 0.11 |
| *t<sub>QA,i</sub>* | 0.2 | **0.7** | *t<sub>QA,i</sub>* | 0.2 | **1.2** |
| *p<sub>Q,i</sub>* | 0 | 1 | *p<sub>Q,i</sub>* | 0 | 1 |
| *K<sub>A</sub>* | 10,000 |  | *K<sub>A</sub>* | 10,000 |  |
| *K<sub>Q</sub>* | 10,000 |  | *K<sub>Q</sub>* | 10,000 |  |
| Clone Fitness | *α*<sub>1</sub> = 0.1 | *α*<sub>2</sub> = 0.01 | Clone Fitness | *α*<sub>1</sub> = 0.1 | *α*<sub>2</sub> = 0.01 |
| Invasion Fitness | **L<sub>1,2</sub> ≈ 0.02** | *L*<sub>2,1</sub> ≈ 0.005 | Invasion Fitness | **L<sub>1,2</sub> ≈ −0.004** | *L*<sub>2,1</sub> ≈ 0.005 |

**Table B2.**
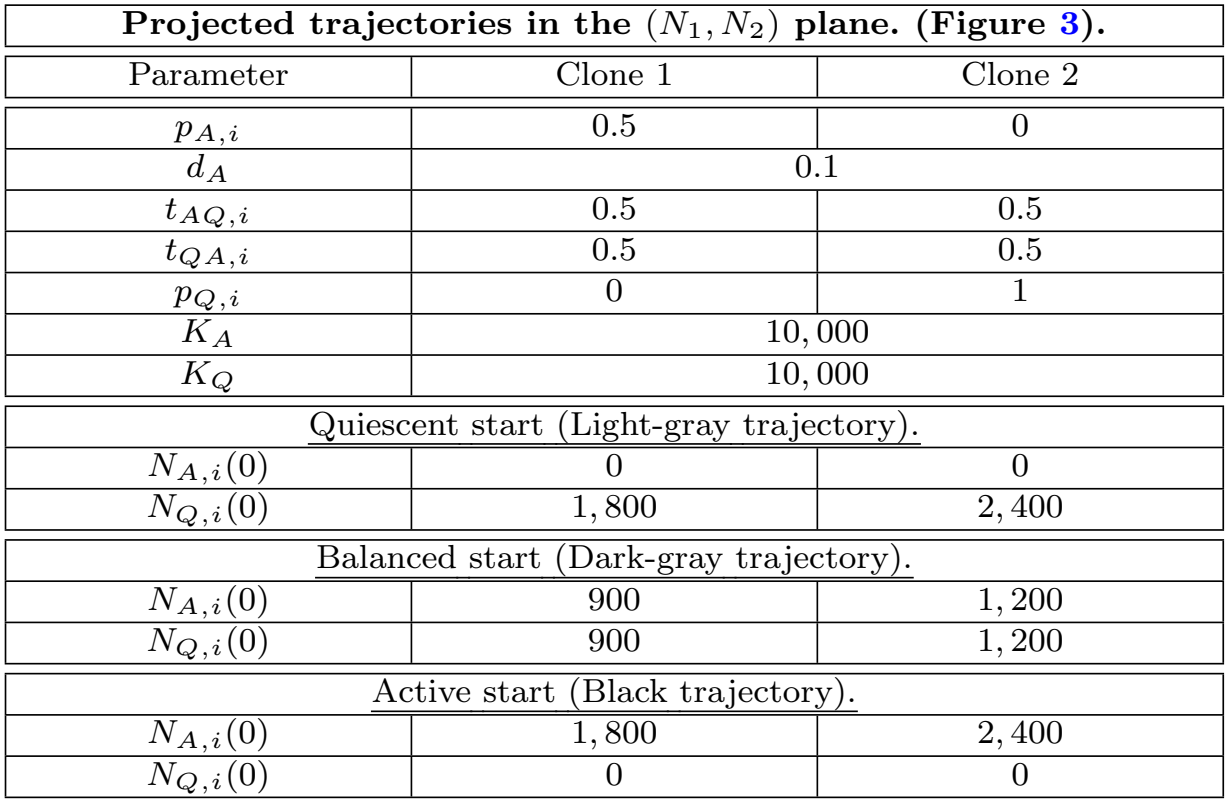
Parameters used in the simulations depicted in Figure 3.

| **Projected trajectories in the (*N*<sub>1</sub>, *N*<sub>2</sub>) plane. (Figure 3).** |  |  |
| Parameter | Clone 1 | Clone 2 |
|---|---|---|
| *p*<sub>*A,i*</sub> | 0.5 | 0 |
| *d*<sub>*A*</sub> | 0.1 |  |
| *t*<sub>*AQ,i*</sub> | 0.5 | 0.5 |
| *t*<sub>*QA,i*</sub> | 0.5 | 0.5 |
| *p*<sub>*Q,i*</sub> | 0 | 1 |
| *K*<sub>*A*</sub> | 10,000 |  |
| *K*<sub>*Q*</sub> | 10,000 |  |
| Quiescent start (Light-gray trajectory). |  |  |
| *N*<sub>*A,i*</sub>(0) | 0 | 0 |
| *N*<sub>*Q,i*</sub>(0) | 1,800 | 2,400 |
| Balanced start (Dark-gray trajectory). |  |  |
| *N*<sub>*A,i*</sub>(0) | 900 | 1,200 |
| *N*<sub>*Q,i*</sub>(0) | 900 | 1,200 |
| Active start (Black trajectory). |  |  |
| *N*<sub>*A,i*</sub>(0) | 1,800 | 2,400 |
| *N*<sub>*Q,i*</sub>(0) | 0 | 0 |

**Table B3.** Parameters used in the simulations depicted in Figure 4.

| **Dynamics of neutral-affinity clones (Figure 4).** |  |  |  |  |  |
| **Population Growth.** |  |  | **Population Decline.** |  |  |
| Parameter | Clone 1 | Clone 2 | Parameter | Clone 1 | Clone 2 |
|---|---|---|---|---|---|
| *p<sub>A,i</sub>* | 0.45 | 0.05 | *p<sub>A,i</sub>* | 0.45 | 0.05 |
| *d<sub>A</sub>* | **0.1** |  | *d<sub>A</sub>* | **0.49** |  |
| *t<sub>AQ,i</sub>* | 0.5 | 0.5 | *t<sub>AQ,i</sub>* | 0.5 | 0.5 |
| *t<sub>QA,i</sub>* | 0.5 | 0.5 | *t<sub>QA,i</sub>* | 0.5 | 0.5 |
| *p<sub>Q,i</sub>* | 0.1 | 0.9 | *p<sub>Q,i</sub>* | 0.1 | 0.9 |
| *K<sub>A</sub>* | 10,000 |  | *K<sub>A</sub>* | 10,000 |  |
| *K<sub>Q</sub>* | 10,000 |  | *K<sub>Q</sub>* | 10,000 |  |
| Clone Fitness (*α*) | **0.4** |  | Clone Fitness (*α*) | **0.01** |  |
| Proliferation efficiency (Φ) | **0.8** |  | Proliferation efficiency (Φ) | **0.02** |  |

**Table B4.** Activation parameters and corresponding niche affinities used in the simulations depicted in Figure 5. All other clone parameters are the same as presented for the growth scenario of table B3.

| **Invasion Dynamics with Same Fitness (Figure 5).** |  |  |  |  |  |  |  |
|  |  | QI-biased clone |  |  |  |  |  |
|  |  | Low Affinity |  | Neutral Affinity |  | High Affinity |  |
|---|---|---|---|---|---|---|---|
| QD-biased clone | Low Affinity | *t*<sub>*QA*,1</sub> = 0.75 | *t*<sub>*QA*,2</sub> = 0.75 | *t*<sub>*QA*,1</sub> = 0.5 | *t*<sub>*QA*,2</sub> = 0.75 | *t*<sub>*QA*,1</sub> = 0.25 | *t*<sub>*QA*,2</sub> = 0.75 |
|  |  | *κ*<sub>1</sub> = −2,500 | *κ*<sub>2</sub> = −2,500 | *κ*<sub>1</sub> = 0 | *κ*<sub>2</sub> = −2,500 | *κ*<sub>1</sub> = 2,500 | *κ*<sub>2</sub> = −2,500 |
|  | Neutral Affinity | *t*<sub>*QA*,1</sub> = 0.75 | *t*<sub>*QA*,2</sub> = 0.5 | *t*<sub>*QA*,1</sub> = 0.5 | *t*<sub>*QA*,2</sub> = 0.5 | *t*<sub>*QA*,1</sub> = 0.25 | *t*<sub>*QA*,2</sub> = 0.5 |
|  |  | *κ*<sub>1</sub> = −2,500 | *κ*<sub>2</sub> = 0 | *κ*<sub>1</sub> = 0 | *κ*<sub>2</sub> = 0 | *κ*<sub>1</sub> = 2,500 | *κ*<sub>2</sub> = 0 |
|  | High Affinity | *t*<sub>*QA*,1</sub> = 0.75 | *t*<sub>*QA*,2</sub> = 0.25 | *t*<sub>*QA*,1</sub> = 0.5 | *t*<sub>*QA*,2</sub> = 0.25 | *t*<sub>*QA*,1</sub> = 0.25 | *t*<sub>*QA*,2</sub> = 0.25 |
|  |  | *κ*<sub>1</sub> = −2,500 | *κ*<sub>2</sub> = 2,500 | *κ*<sub>1</sub> = 0 | *κ*<sub>2</sub> = 2,500 | *κ*<sub>1</sub> = 2,500 | *κ*<sub>2</sub> = 2,500 |

**Table B5.**
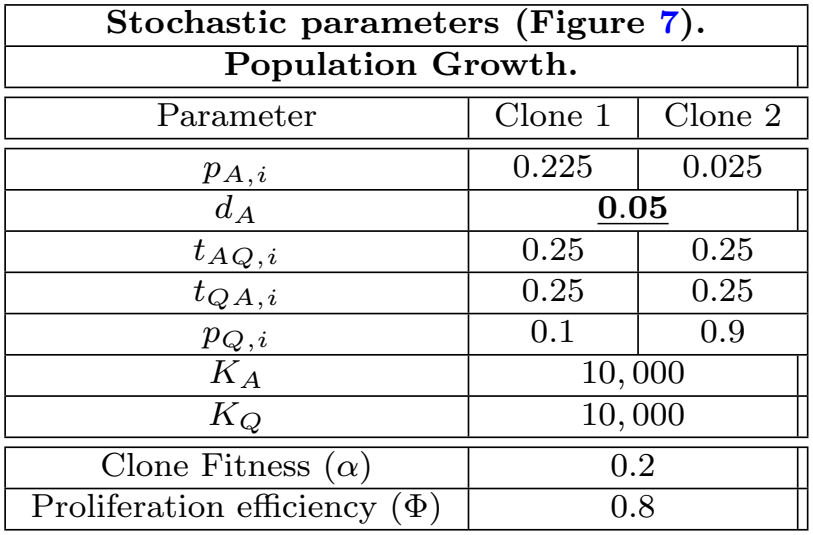
Parameters used in the simulations depicted in Figure 7. The rates are the same as the ones presented in the growth scenario in Table B3, but divided by two (in order to satisfy *β* = 1) and, as a consequence, they describe the same deterministic dynamics but with a different time scale.

| **Stochastic parameters (Figure 7).** |  |  |
| **Population Growth.** |  |  |
| Parameter | Clone 1 | Clone 2 |
|---|---|---|
| *p<sub>A,i</sub>* | 0.225 | 0.025 |
| *d<sub>A</sub>* | **0.05** |  |
| *t<sub>AQ,i</sub>* | 0.25 | 0.25 |
| *t<sub>QA,i</sub>* | 0.25 | 0.25 |
| *p<sub>Q,i</sub>* | 0.1 | 0.9 |
| *K<sub>A</sub>* | 10,000 |  |
| *K<sub>Q</sub>* | 10,000 |  |
| Clone Fitness (*α*) | 0.2 |  |
| Proliferation efficiency (Φ) | 0.8 |  |

## Notes

### Competing Interest Statement

The authors have declared no competing interest.

## References

Afenya, E.K., Ouifki, R., Camara, B.I., Mundle, S.D.: Mathematical modeling of bone marrow – peripheral blood dynamics in the disease state based on current emerging paradigms, part I. Mathematical Biosciences 274, 83–93 (2016) 10.1016/j.mbs.2016.01.010. Accessed 2026-07-24

Busch, K., Klapproth, K., Barile, M., Flossdorf, M., Holland-Letz, T., Schlenner, S.M., Reth, M., Höfer, T., Rodewald, H.-R.: Fundamental properties of unperturbed haematopoiesis from stem cells in vivo. Nature 518(7540), 542–546 (2015) 10.1038/nature14242. Accessed 2026-07-28

Challen, G., Goodell, M.A.: Clonal Hematopoiesis: Mechanisms Driving Dominance of Stem Cell Clones. Blood, 2020006510 (2020) 10.1182/blood.2020006510. Accessed 2026-07-24

Cullen, S.M., Mayle, A., Rossi, L., Goodell, M.A.: Hematopoietic Stem Cell Development. In: Current Topics in Developmental Biology vol. 107, pp. 39–75. Elsevier, ??? (2014). 10.1016/B978-0-12-416022-4.00002-0. https://linkinghub.elsevier.com/retrieve/pii/B9780124160224000020 Accessed 2026-07-04

Constable, G.W.A., Rogers, T., McKane, A.J., Tarnita, C.E.: Demographic noise can reverse the direction of deterministic selection. Proceedings of the National Academy of Sciences 113 (2016) 10.1073/pnas.1603693113

Ema, H., Morita, Y., Suda, T.: Heterogeneity and hierarchy of hematopoietic stem cells. Experimental Hematology 42(2), 74–822 (2014) 10.1016/j.exphem.2013.11.004. Accessed 2026-07-04

Essers, M.A.G., Offner, S., Blanco-Bose, W.E., Waibler, Z., Kalinke, U., Duchosal, M.A., Trumpp, A.: IFNa activates dormant haematopoietic stem cells in vivo. Nature 458(7240), 904–908 (2009) 10.1038/nature07815. Accessed 2026-07-24

Froid, M., Branciamore, S., Chen, Z., Frankhouser, D., Fu, Y.-H., Ambriz, J.R., Nguyen, L.X.T., Irizarry, J., Kuo, Y.-H., O’Meally, D., Zhang, B., Marcucci, G., Rockne, R., Basanta, D.: Overcoming vascular niche–mediated TKI resistance in acute myeloid leukemia through miR-126 inhibition. npj Systems Biology and Applications 12(1), 38 (2026) 10.1038/s41540-026-00675-6. Accessed 2026-07-24

Glauche, I., Moore, K., Thielecke, L., Horn, K., Loeffler, M., Roeder, I.: Stem Cell Proliferation and Quiescence—Two Sides of the Same Coin. PLoS Computational Biology 5(7), 1000447 (2009) 10.1371/journal.pcbi.1000447. Accessed 2026-07-23

Hoffmann, H., Thiede, C., Glauche, I., Bornhaeuser, M., Roeder, I.: Differential response to cytotoxic therapy explains treatment dynamics of acute myeloid leukaemia patients: insights from a mathematical modelling approach. Journal of The Royal Society Interface 17(170), 20200091 (2020) 10.1098/rsif.2020.0091. Accessed 2026-07-24

Harnisch, C., Uschner, F., Roeder, I., Glauche, I., Fassoni, A.: Niche-controlled proliferation of leukemic stem cells: Insights from integrative modeling approaches. Bulletin of Mathematical Biology 88(12), 231 (2026)

Jäkel, F., Worm, O., Lange, S., Mertelsmann, R.: A stochastic model of myeloid cell lineages in hematopoiesis and pathway mutations in acute myeloid leukemia. PLOS ONE 13(10), 0204393 (2018) 10.1371/journal.pone.0204393. Accessed 2026-07-24

Klein, A.M., Simons, B.D.: Universal patterns of stem cell fate in cycling adult tissues. Development 138(15), 3103–3111 (2011) 10.1242/dev.060103

Lin, Y.T., Kim, H., Doering, C.R.: Features of fast living: On the weak selection for longevity in degenerate birth-death processes. Journal of Statistical Physics 148, 647–663 (2012) 10.1007/s10955-012-0479-9

Morcos, M.N.F., Li, C., Munz, C.M., Greco, A., Dressel, N., Reinhardt, S., Sameith, K., Dahl, A., Becker, N.B., Roers, A., Höfer, T., Gerbaulet, A.: Fate mapping of hematopoietic stem cells reveals two pathways of native thrombopoiesis. Nature Communications 13(1), 4504 (2022) 10.1038/s41467-022-31914-z. Accessed 2026-07-24

Méléard, S., Villemonais, D.: Quasi-stationary distributions and population processes. Probability Surveys 9, 340–410 (2012) 10.1214/11-PS191

Nåsell, I.: Extinction and quasi-stationarity in the Verhulst logistic model. Journal of Theoretical Biology 211(1), 11–27 (2001)

Ovaskainen, O., Meerson, B.: Stochastic models of population extinction. Trends in Ecology & Evolution 25(11), 643–652 (2010) 10.1016/j.tree.2010.07.009

Pedersen, R.K., Andersen, M., Skov, V., Kjær, L., Hasselbalch, H.C., Ottesen, J.T., Stiehl, T.: HSC Niche Dynamics in Regeneration, Pre-malignancy, and Cancer: Insights From Mathematical Modeling. Stem Cells 41(3), 260–270 (2023) 10.1093/stmcls/sxac079. Accessed 2026-07-23

Pedersen, R.K., Andersen, M., Stiehl, T., Ottesen, J.T.: Understanding Hematopoietic Stem Cell Dynamics—Insights from Mathematical Modelling. Current Stem Cell Reports 9(1), 9–16 (2023) 10.1007/s40778-023-00224-5. Accessed 2026-07-24

Pinho, S., Frenette, P.S.: Haematopoietic stem cell activity and interactions with the niche. Nature Reviews Molecular Cell Biology 20(5), 303–320 (2019) 10.1038/s41580-019-0103-9. Accessed 2026-07-04

Pereira, A.L., Galli, S., Nombela-Arrieta, C.: Bone marrow niches for hematopoietic stem cells. HemaSphere 8(8), 133 (2024) 10.1002/hem3.133. Accessed 2026-07-04

Pujo-Menjouet, L.: Blood Cell Dynamics: Half of a Century of Modelling. Mathematical Modelling of Natural Phenomena 11(1), 92–115 (2016) 10.1051/mmnp/201611106. Accessed 2026-07-24

Parsons, T.L., Quince, C.: Fixation in haploid populations exhibiting density dependence i: The non-neutral case. Theoretical Population Biology 72, 121–135 (2007) 10.1016/j.tpb.2006.11.004

Radtke, S., Enstrom, M.R., Pande, D., Duke, E.R., Cardozo Ojeda, E.F., Madhu, R., Owen, S., Kanestrom, G., Cui, M.L., Perez, A.M., Schiffer, J.T., Kiem, H.-P.: Stochastic fate decisions of HSCs after transplantation: early contribution, symmetric expansion, and pool formation. Blood, 2022018564 (2023) 10.1182/blood.2022018564. Accessed 2026-07-24

Roeder, I., Horn, K., Sieburg, H.-B., Cho, R., Muller-Sieburg, C., Loeffler, M.: Characterization and quantification of clonal heterogeneity among hematopoietic stem cells: a model-based approach. Blood 112(13), 4874–4883 (2008) 10.1182/blood-2008-05-155374. Accessed 2026-07-24

Roeder, I., Loeffler, M.: A novel dynamic model of hematopoietic stem cell organization based on the concept of within-tissue plasticity. Experimental Hematology 30(8), 853–861 (2002) 10.1016/S0301-472X(02)00832-9. Accessed 2026-07-24

Stiehl, T., Ho, A.D., Marciniak-Czochra, A.: Mathematical modeling of the impact of cytokine response of acute myeloid leukemia cells on patient prognosis. Scientific Reports 8(1), 2809 (2018) 10.1038/s41598-018-21115-4. Accessed 2026-07-24

Stiehl, T.: Multiplicity of Time Scales in Blood Cell Formation and Leukemia: Contributions of Computational Disease Modeling to Mechanistic Understanding and Personalized Medicine. In: Booß-Bavnbek, B., Hesselbjerg Christensen, J., Richardson, K., Vallès Codina, O. (eds.) Multiplicity of Time Scales in Complex Systems, pp. 327–400. Springer, Cham (2023). https://doi.org/10.1007/16618202373. https://link.springer.com/10.1007/16618202373 Accessed 2026-07-28

Takahashi, M., Barile, M., Chapple, R.H., Tseng, Y.-j., Nakada, D., Busch, K., Fanti, A.-K., Säwén, P., Bryder, D., Höfer, T., Göttgens, B.: Reconciling Flux Experiments for Quantitative Modeling of Normal and Malignant Hematopoietic Stem/Progenitor Dynamics. Stem Cell Reports 16(4), 741–753 (2021) 10.1016/j.stemcr.2021.02.020. Accessed 2026-07-28

Vilela, Y.G.: Population models in cell biology: exploring cancer adaptive therapy and hematopoietic stem cell dynamics. PhD Thesis, Federal University of Minas Gerais (October 2025). https://hdl.handle.net/1843/1130 Accessed 2026-07-27

Vilela, Y.G., Thielecke, L., Fassoni, A.C., Glauche, I.: Long-term clonal analysis using stochastic models reveals heterogeneity and quiescence of hematopoietic stem cells. Computers in Biology and Medicine 208, 111650 (2026) 10.1016/j.compbiomed.2026.111650. Accessed 2026-07-23

Wilson, A., Laurenti, E., Oser, G., Van Der Wath, R.C., Blanco-Bose, W., Jaworski, M., Offner, S., Dunant, C.F., Eshkind, L., Bockamp, E., Lió, P., MacDonald, H.R., Trumpp, A.: Hematopoietic Stem Cells Reversibly Switch from Dormancy to Self-Renewal during Homeostasis and Repair. Cell 135(6), 1118–1129 (2008) 10.1016/j.cell.2008.10.048. Accessed 2026-07-24

